# ScPertComb: A virtual combination therapy model to bridge pharmacogenomic screens and patient single-cell ecosystems

**DOI:** 10.64898/2026.11.26.769383

**Authors:** Fei Zhou, Chengzhuang Yu, Yinyin Wang

## Abstract

Predicting drug response across heterogeneous cell populations of patients is a central challenge for artificial intelligence virtual cells in the field of precision medicine. Despite the emerging advanced framework, combination therapy was rarely covered. Clinical efficacy of combination therapy depends on whether it covers heterogeneous malignant states while limiting effects on normal cells. Here, we present ScPertComb, a virtual treatment framework that transfers pharmacogenomic response knowledge from 863 cancer cell lines to patient-specific single-cell ecosystems. In acute myeloid leukemia, ScPertComb resolved lineage-specific therapeutic vulnerabilities and distinguished clinical response. In summary, ScPertComb established a cross-scale virtual intervention framework for patient-specific combination response, advancing treatment-oriented artificial-intelligence virtual cells for precision combination medicine.

## 1. Introduction

The development of artificial intelligence virtual cells (AIVCs) provides promising precision medicine as it allowed us to foresee how one drug affect heterogeneous cellular populations^1^. Tumours are not homogeneous therapeutic targets but patient-specific ecosystems comprising malignant populations with distinct differentiation states. Consequently, clinical response cannot always be explained by an average drug-sensitivity estimate at the patient level^2^. This challenge becomes particularly important for combination therapy, where therapeutic success depends on whether multiple drugs collectively eliminate diverse malignant states while avoiding clinically consequential toxicity to normal populations^3^. Precision combination therapy therefore requires models that resolve therapeutic vulnerability at the level of individual cellular states and evaluate the collective coverage of an entire clinical combination therapy^2,4^.

Large-scale pharmacogenomic resources, including GDSC^5^, CCLE^6,7^, CTRP^8^ and PRISM^9^, have systematically measured drug responses across hundreds of cancer cell lines and provide a rich source of therapeutic prediction. However, these measurements are predominantly generated in experimentally tractable bulk cell-line systems and therefore capture only a restricted feature of the cellular heterogeneity encountered in clinical tumours^10–12^. Conversely, single-cell transcriptomics can resolve patient-specific malignant and normal cell populations at high resolution but rarely provide matched drug-response measurements for the same cells. Thus, it is a fundamental cross-scale challenge for translating experimental pharmacology into individualized therapeutic prediction^13,14^.

Existing computational approaches address only parts of this challenge. Gene-signature and pathway-enrichment methods can project known drug targets or response programs onto single-cell transcriptomes but typically provide relative associations rather than calibrated cell-specific response estimates^1,13,15,16^. Transfer-learning approaches have begun to use labelled cancer cell-line pharmacogenomic data to infer drug sensitivity in patient single cells^10,17–21^, yet most models remain focused on individual drugs. Meanwhile, single-cell perturbation models learn transcriptional responses directly from chemical perturbation datasets^22–41^, but their generalization is constrained by the limited experimentally measurements^14^ and therefore may not encode the pharmacological determinants required to distinguish vulnerability to different therapeutic drugs^12^. Thus, it remains challenge to transfer drug-specific response supervision across experimental scales while preserving patient-specific cellular heterogeneity.

Another challenge arises because clinical oncology is predominantly based on combination strategy rather than single drug. Conventional drug-combination models commonly quantify synergy using experimentally measured or predicted combination responses^42,43^. However, pharmacological synergy and patient-level therapeutic coverage are conceptually distinct. A drug pair may exhibit synergistic activity in an experimental system yet remain clinically ineffective for a particular patient if important malignant cell states are resistant to all drugs of combinational therapies^44^. For patient-specific drug response prediction, the premise of drug precision response prediction is therefore not only whether two drugs interact synergistically, but which cellular states are covered by at least one drug of combination therapy and which states escape the entire therapeutic combination^11,45^.

A third challenge is that the biological consequences of treatment escape are unlikely to be determined solely by the number of residual cells^36^. Cellular populations differ substantially in their capacity for persistence, regeneration, and disease propagation^46^. Stem-like malignant cell populations, in particular, have been associated with treatment resistance and relapse^47^. Consequently, averaging response predictions across all tumour cells can obscure rare but clinically consequential resistant states^48^. A virtual drug response prediction model should therefore distinguish simple predicted resistance from high-risk residual cellular states that combine treatment escape with cellular programs associated with regenerative or stem-like potential^49^. Such a feature could provide a more biologically grounded bridge between cell-level drug vulnerability and patient-level treatment outcome^31^.

These challenges motivate patient-oriented AIVC for drug combination. Our hypnosis is that a clinically actionable virtual-cell framework can focus on cellular states that are eliminated, spared, or retained after treatment for giving a patient’s pretreatment cellular ecosystem and a therapeutic combination therapy. Here, we introduce ScPertComb, a two-stage cross-scale virtual treatment framework that transfers pharmacogenomic response knowledge from experimentally characterized cancer cell lines to patient single-cell ecosystems.

In the first stage, we develop ScPertSD, a single-drug vulnerability model that integrates four complementary features: drug–gene pharmacogenomic network priors, perturbation-derived drug-state features, sample-level transcriptomic features learned by an autoencoder, and cellular-context features derived from single-cell foundation models. In the second stage, ScPertComb was developed based on ScPertSD to integrates cell-resolution predictions for all drugs within a clinical combination therapy, ultimately constructing a virtual treatment coverage landscape. Cells predicted to resist every drug of one combination therapy are defined as potential treatment-escaping states, whereas sensitivity to at least one drug represents predicted coverage. Then, the overall drug response of combination therapy was defined as Combination Residual Score (CRS), which is based on high-risk resistant cellular burden following virtual treatment following drug combination.

Together, ScPertComb establishes a cross-scale computational framework connecting experimental drug response, patient cellular heterogeneity, and combination-level therapeutic coverage. By shifting the objective from average drug-sensitivity prediction toward patient-specific virtual treatment modeling, ScPertComb provides a novel a virtual cell combination model (VCCM) for precision combination therapy.

## 2. Results

### 2.1 ScPertComb enables cross-scale virtual treatment modeling from pharmacogenomic screens to patient single cells

ScPertComb was developed to address the cross-scale disconnect between experimentally measured drug responses and patient-specific cellular heterogeneity (**Fig. 1a**). Large-scale pharmacogenomic screens provide extensive response labels across cancer cell lines, whereas clinical single-cell datasets resolve heterogeneous malignant and normal cell states but rarely contain matched perturbation measurements. We therefore defined virtual cell combination model ScPertComb as a two-stage virtual intervention prediction tasks. The first task is transferring single-drug response knowledge from pharmacogenomic systems to patient cellular states by multimodal features. Then, the second task is integrating these cell-resolved drug response across the drugs contained in a clinical combination therapy was as drug combination response score for prediction clinical response.

**Figure 1.**
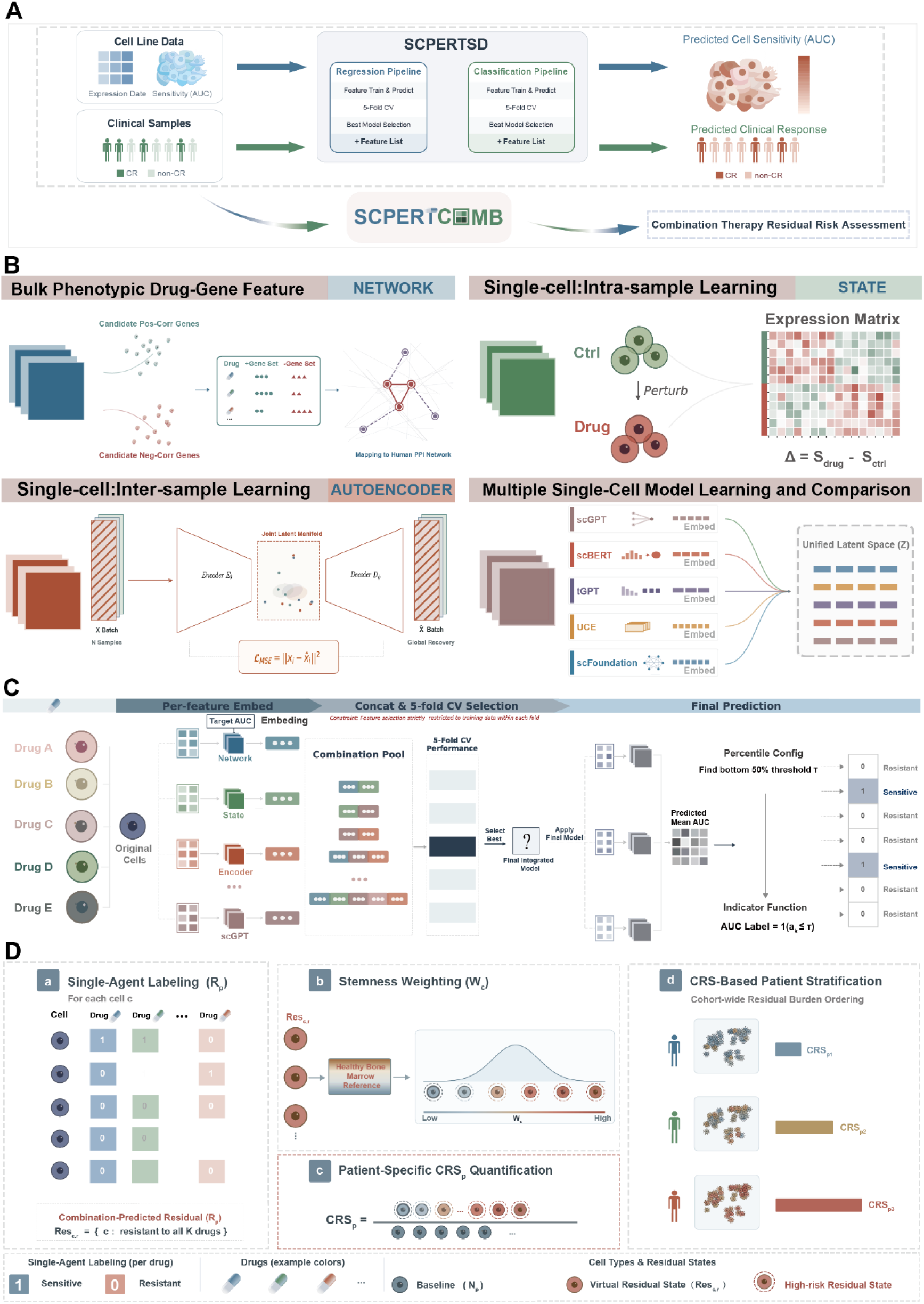
| Overview of the ScPertComb framework for cross-scale virtual combination therapy. **(A)** Schematic overview of ScPertComb. ScPertSD first learns drug-specific response relationships from pharmacogenomic profiles of cancer cell lines and transfers this information to patient single-cell transcriptomes to infer cell-resolved drug vulnerability. ScPertComb subsequently integrates single-drug predictions across all drugs of a clinical combination therapy to reconstruct virtual treatment coverage and identify cellular states predicted to escape treatment. **(B)** Four complementary feature classes used by ScPertSD. Drug-specific pharmacological information is encoded by pharmacogenomic drug–gene network features and perturbation-informed state features, whereas cellular context is represented by sample-level autoencoder features and pretrained single-cell foundation-model features. **(C)** Independent ScPertSD models were trained for 76 drugs and applied to patient single-cell transcriptomes to generate continuous cell-level drug-response predictions. Cells were classified into predicted sensitive or resistant states using prespecified thresholds. **(D)** ScPertComb integrates combination therapy-wide resistance with a healthy BM-anchored stemness weight to derive the Combination Residual Score (CRS), which quantifies predicted treatment-escaping burden and defines high-risk residual states for patient stratification.

At the first stage, ScPertSD was developed to predict the vulnerability of a cellular state to an individual drug by jointly fusion of drug-specific pharmacological features and sample-specific cellular context features. Drug-specific features was represented by pharmacogenomic drug–gene networks and perturbation-derived drug-state features, whereas cellular context was represented by sample-level autoencoder features and transcriptomic features derived from single-cell foundation models, including scGPT^50^, scBERT^51^, tGPT^52^, UCE^53^ and scFoundation^14^ (**Fig. 1b**). ScPertSD models were trained for 76 drugs using response measurements across 863 cancer cell lines. Once transferred to patient single cells, each model generated a virtual cell-resolved drug response for its corresponding drug (**Fig. 1c**).

At the second stage, ScPertComb integrated separate drug response prediction of ScPertSD model for each drug in the actual combination therapy administered to each patient. Rather than conventional synergy model, ScPertComb asks whether the drugs of one combination therapy collectively cover heterogeneous malignant states. Cells predicted to be resistant to all drugs of combination therapy were regarded as potential virtual residual states, whereas cells sensitive to at least one drug were considered therapeutically covered. Moreover, treatment-escaping cell populations may show diversity clinical response according to their varied degree of stem. Thus, ScPertComb was introduced as Combination Residual Score (CRS) by integrating overall resistance score of combination therapy and stemness of individual cells (**Fig. 1d**).

### 2.2 Drug-specific pharmacogenomic priors anchor transferable single-cell vulnerability prediction

Using this cross-scale framework, ScPertSD was first trained using gene-expression profiles from 863 cancer cell lines and sensitivity measurements for 76 anticancer drugs^9,54^. We systematically evaluated four feature classes, including drug–gene network (network), perturbation-state (state), autoencoder (autoencoder), and single-cell foundation-model features (scGPT), both individually and in multimodal combinations.

Among single modalities, drug-specific network features consistently provide the strongest predictive signal (**Fig. S1a**), indicating that transferable response information is concentrated in pharmacologically related gene programs rather than in generic transcriptomic features alone. Perturbation-state features provided complementary information, with network_state, network_autoencoder_state, and network_state_scGPT among the leading multimodal configurations. For cytarabine, the network-only model achieved an AUROC of 0.69 (*R*² = 0.18, Pearson *r* = 0.40, *P* = 1.0 × 10^−3^; MSE = 0.01), whereas incorporation of perturbation-state information increased the AUROC to 0.71 for both network_state and network_autoencoder_state (**Fig. 2a**).

**Figure 2.**
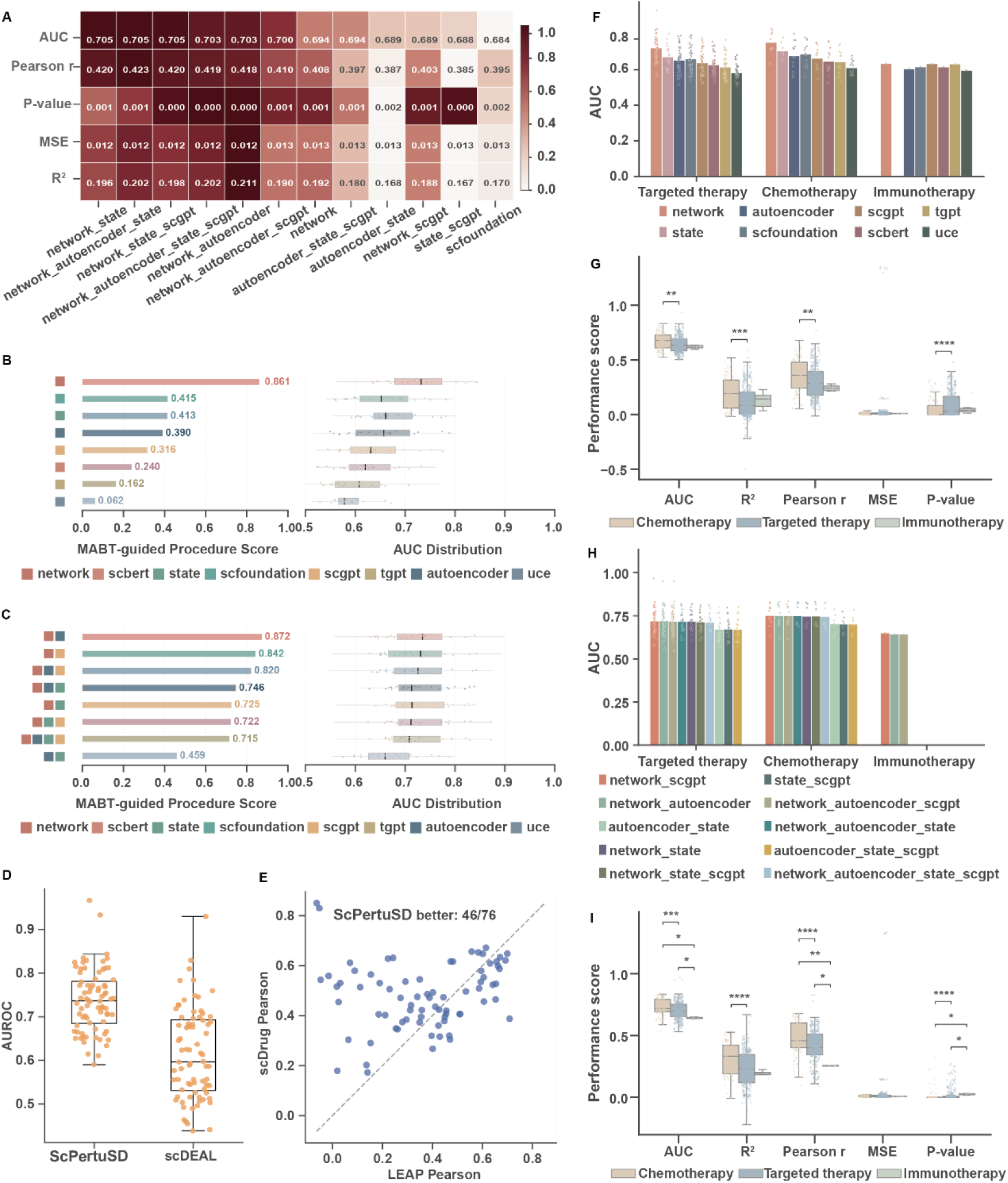
| Drug-specific pharmacogenomic priors anchor transferable response prediction by ScPertSD. **(A)** Performance of the 12 leading multimodal feature combinations for cytarabine response prediction across five evaluation metrics. **(B-C)** Distribution of the MABT-guided procedure ranking scores across 76 drugs for **(B)** eight single-modality feature sets and **(C)** eight representative multimodal feature combinations. **(D)** Comparison of AUROC between ScPertSD and scDEAL across shared single-drug benchmarks. Each point represents one drug. **(E)** Comparison of Pearson correlation coefficients between ScPertSD and LEAP across 76 drug-response regression tasks. **(F)** Mean AUROC of the ten highest-ranked single-modality feature sets across chemotherapy, targeted therapy and immunotherapy drug classes. Feature sets were ranked by their median performance across all evaluated drugs. **(G)** Overall comparison of single-modality features across five performance metrics. Higher values indicate better performance for AUROC, *R*^2^and Pearson *r*, whereas lower values indicate better performance for MSE and correlation *P*values. **(H)** Performance of the ten leading multimodal feature combinations across chemotherapy, targeted therapy and immunotherapy drug classes. **(I)** Distribution of the five-evaluation metrics across all evaluated multimodal feature combinations. Statistical comparisons were performed using two-sided Wilcoxon signed-rank tests, with Benjamini–Hochberg correction for multiple comparisons. Significance is indicated as ns, *q* ≥ 0.05; \**q* < 0.05; \*\**q* < 10^−2^; \*\*\**q* < 10^−3^; and \*\*\*\**q* < 10^−4^.

Notably, foundation-model derived feature alone showed limited response-predictive value despite their large-scale pretraining. Their performance improved when combined with drug-specific network features, suggesting that generic cellular features provide complementary contextual information but do not encode sufficient pharmacological specificity. Entropy-weighted TOPSIS^55,56^ followed by multiplicity-adjusted bootstrap tilting (MABT)^57^-guided Shrinkage-Penalty^58^ yielded consistent feature rankings across drugs, with network features contributing the dominant signal and perturbation-state information primarily improving robustness (**Fig. 2b-c**).

ScPertSD was next compared with representative single-drug methods. ScPertSD also achieved a higher median AUROC than scDEAL^16^ across classification tasks and higher Pearson correlations than LEAP^59^ (**Fig. 2d-e**). Cytotoxic drugs and targeted therapies-based drugs achieved similar average AUROCs when using single-modal features, ranging from ∼0.60 to ∼0.75 (**Fig. 2f–g**). For multimodal features, the corresponding ranges were 0.70–0.75 and 0.62–0.72. (**Fig. 2h–i**).

Together, these results suggest that ScPertSD is transferable, and cellular vulnerability is effectively learned when broad cellular-context features are anchored to drug-specific pharmacogenomic knowledge.

### 2.3 Evaluate the virtual cell fate prediction of ScPertSD with lineage tracing data

Pharmacogenomic benchmarking evaluates response transfer across experimental systems but does not directly establish whether predicted vulnerabilities correspond to the fate of individual cells after treatment. We therefore performed an orthogonal and deliberately stringent evaluation using single-cell lineage-tracing datasets in which pretreatment cells could be linked to experimentally observed survival or death after drug exposure (**Fig. 3a**).

**Figure 3.**
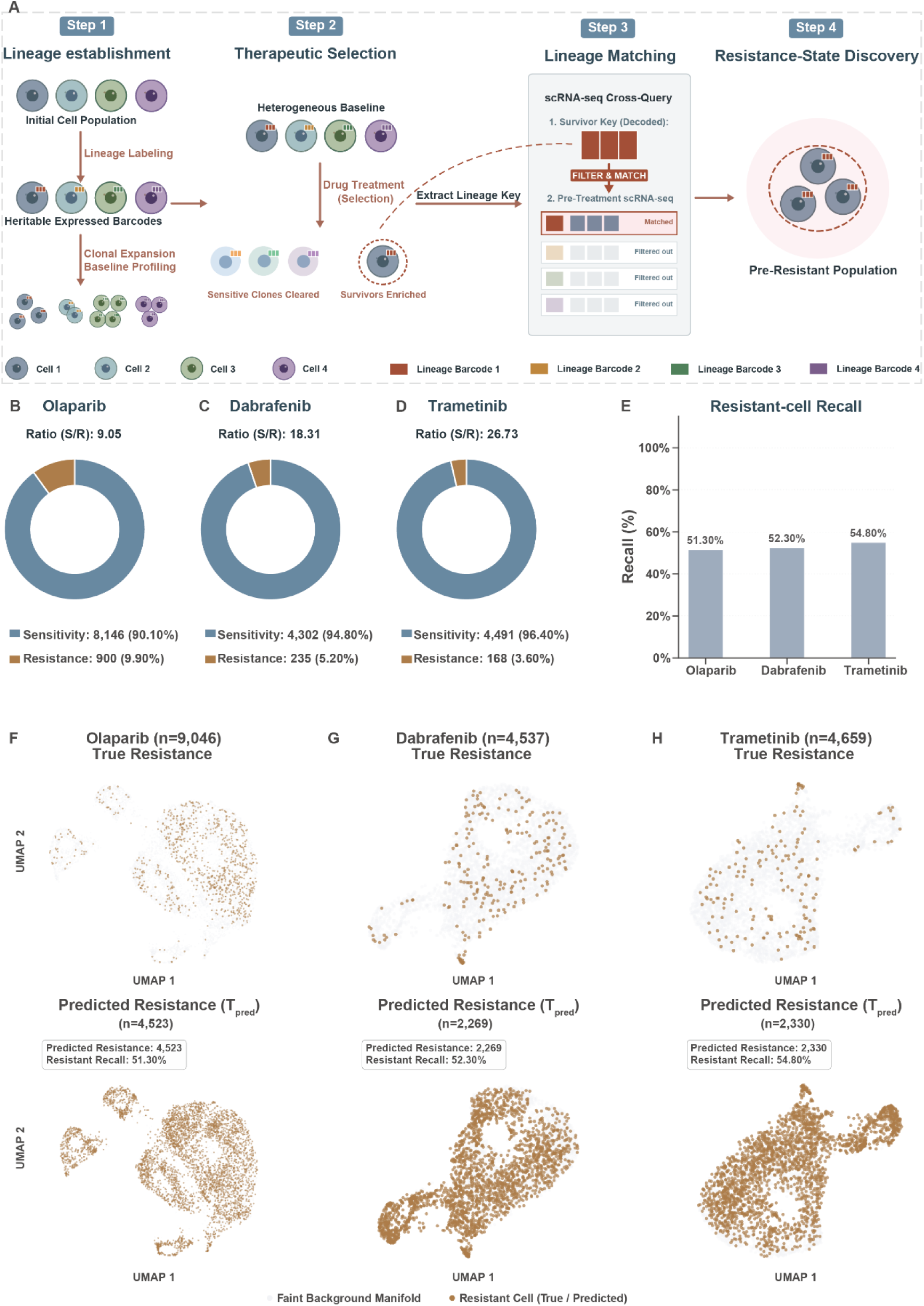
| Lineage-tracing evaluation of ScPertSD-predicted resistance states. **(A)** Schematic of the lineage-tracing strategy used to evaluate cross-context single-cell vulnerability predictions. Lineage barcoding links pretreatment transcriptional states to experimentally observed cell survival after drug exposure, enabling retrospective identification of treatment-sensitive and treatment-resistant populations. **(B-D)** Distribution of lineage-defined sensitive and resistant cells following treatment with **(B)** olaparib, **(C)** dabrafenib and **(D)** trametinib. **(E-G)** UMAP visualization comparing ScPertSD-predicted resistance states with lineage-tracing-defined resistance following **(E)** olaparib, **(F)** dabrafenib and **(G)** trametinib treatment.

We analyzed olaparib-treated Kuramochi ovarian cancer cells (GSE223003^60^) and dabrafenib- or trametinib-treated WM989 melanoma cells (GSE279162^61^). These datasets were strongly imbalanced toward treatment-sensitive outcomes, with 90.10%, 94.80%, and 96.40% of traced cells classified as dead after olaparib, dabrafenib, and trametinib treatment, respectively (**Fig. 3b-d)**. Across the three treatments, the ground-truth lineage-tracing labels and ScPertSD-predicted resistance labels are visualized on UMAP embeddings (**Fig. 3e–g**).

### 2.4 ScPertSD resolves patient- and lineage-specific therapeutic vulnerability in AML

We next investigated whether cross-scale vulnerability modeling could resolve clinically relevant heterogeneity within patient-specific cellular ecosystems. We applied ScPertSD to a pretreatment AML cohort^62^ of 13 pediatric AML patients from the National Genomics Data Center (HRA00100965), comprising 71,254 malignant and 26,775 non-malignant cells (**Fig. 4a**). Nine patients received standard-dose cytarabine, daunorubicin, and etoposide (SDC), whereas four received low-dose cytarabine (LDC) in combination with idarubicin or mitoxantrone, designated LDC-I (cytarabine + idarubicin) and LDC-M (cytarabine + mitoxantrone). Clinical outcomes included complete response (CR; *n* = 10) and partial response (PR; *n* = 3)(**Fig. 4b**). Based on the original cohort annotations, cells were assigned to 32 identities, encompassing normal hematopoietic populations, malignant HSC-like and LMPP-like states, and more differentiated cell types (**Fig. 4c**-**d**).

**Figure 4.**
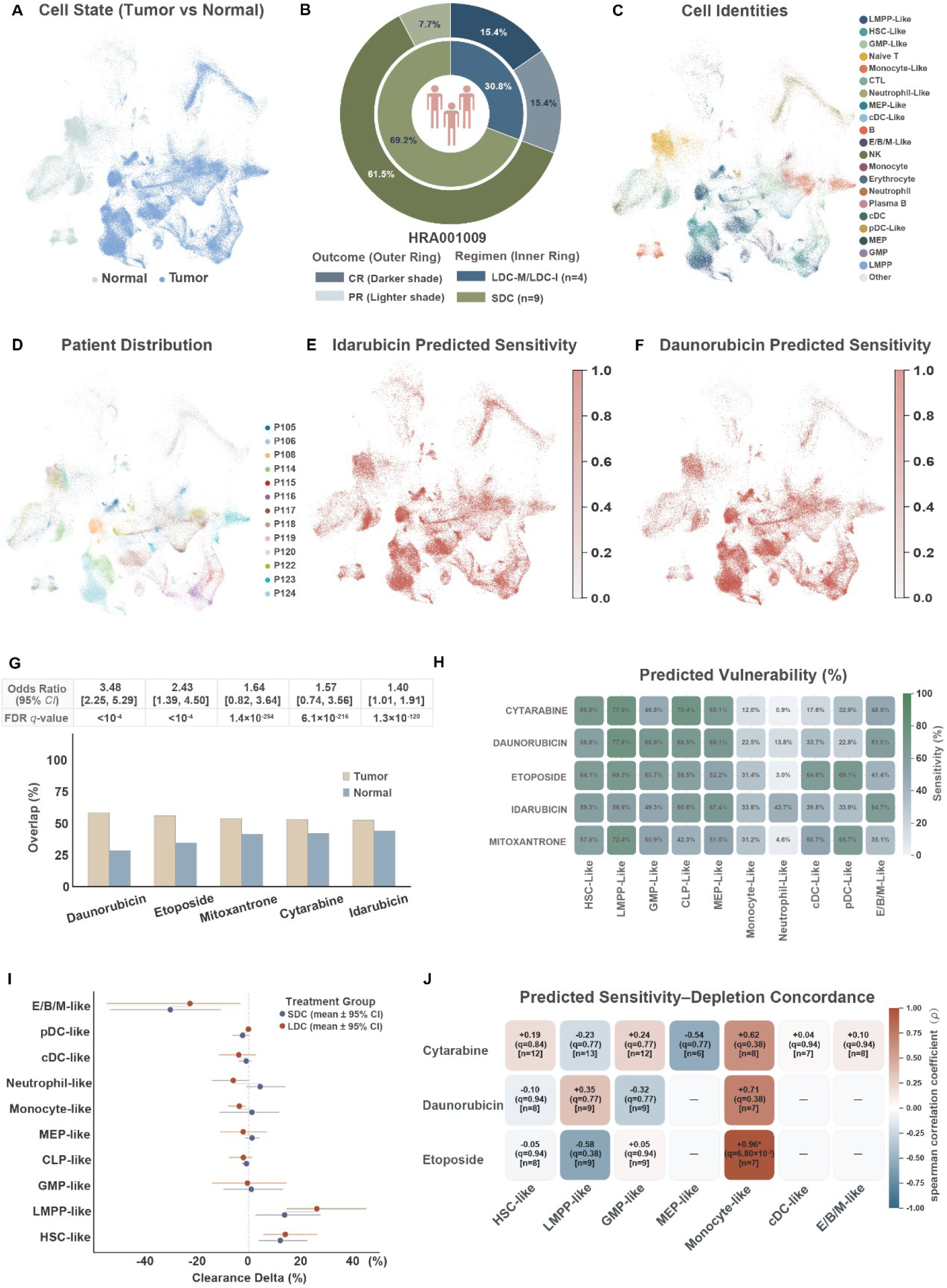
| ScPertSD resolves patient- and lineage-specific therapeutic vulnerability in AML. **(A)** Distribution of patients in the AML main cohort according to clinical response and administered combination therapy. **(B)** UMAP feature of pretreatment AML cells colored by annotated cell identity. **(C-D)** UMAP features colored by **(C)** patient of origin and **(D)** malignant versus non-malignant status. **(E-F)** UMAP features colored by ScPertSD-predicted drug-response scores for **(E)** idarubicin and **(F)** daunorubicin. Lower predicted AUC values indicate greater predicted drug sensitivity. **(G)** Relationship between predicted sensitive/resistant states and malignant/non-malignant status for five frontline AML drugs, illustrating differences in predicted cellular selectivity. **(H)** Distribution of predicted drug sensitivity across 11 malignant AML cell states. **(I)** Treatment-associated clearance delta across 11 malignant cell states, calculated as pretreatment relative abundance minus post-treatment relative abundance. Positive values therefore indicate relative depletion after treatment. **(J)** Spearman correlations between pretreatment predicted-sensitive fractions for individual drugs and combination therapy-associated clearance delta across malignant cell states. Significance is indicated as ns, *q* ≥ 0.05; \**q* < 0.05; \*\**q* < 10^−2^ ; \*\*\**q* < 10^−3^; and \*\*\*\**q* < 10^−4^.

Cell-resolved predictions revealed substantial inter-patient variation in vulnerability to all five frontline drugs (**Fig. 4e–f**, **Fig. S2)**, indicating that the same drugs exert distinct predicted therapeutic pressure across patient-specific cellular ecosystems. Furthermore, we found that different drugs show different sensitivity selection across tumor cells and normal cells. For example, etoposide was predicted to be sensitive in approximately 54% of tumor cells versus 45% of normal cells (*OR* = 2.43; *q* < 1 × 10^−4^), whereas daunorubicin exhibited substantially stronger sensitivity in tumor cell (*OR* = 3.48; *q* < 1 × 10^−4^) (**Fig. 4g**). By contrast, idarubicin showed less favorable malignant-to-normal discrimination. Drug vulnerabilities may also vary across different cell populations that represent malignant differentiation state. LMPP-like and GMP-like populations exhibited relatively broad predicted sensitivity across the evaluated drugs, particularly to daunorubicin, whereas neutrophil-like and monocyte-like populations were comparatively less covered (**Fig. 4h**). These findings suggest that frontline drugs impose distinct therapeutic effects across malignant cell states rather than uniformly targeting the entire tumor population.

To evaluate the clinical relevance of these pretreatment vulnerability landscapes, we compared predicted sensitivity with treatment-associated changes in cellular composition. First, cell-state clearance delta was defined as pretreatment minus post-treatment relative abundance. HSC-like populations declined in both the SDC and LDC cohorts, with clearance deltas of 12.20 and 14.10 percentage points, respectively (**Fig. 4i**). In contrast, the clearance delta of LMPP-like cells under SDC is 26.20%, which is greater depletion than under LDC as 13.80% (**Fig. 4i**). Additionally, the association between sensitive abundance and clearance delta was cell-state dependent. For example, monocytic-like cells showed positive correlation between sensitive abundance and clearance delta for drug cytarabine, daunorubicin, and etoposide (Spearman’s *ρ* = 0.62, 0.71, and 0.96, respectively; **for etoposide,** *q* < 0.05, **Fig. 4j**). By contrast, LMPP-like populations exhibited an inverse association with predicted etoposide sensitivity (Spearman’s *ρ* = −0.58; **Fig. 4j**).

Together, these analyses demonstrate that predicted therapeutic vulnerability in AML is simultaneously patient specific, drug specific and lineage dependent. The heterogeneous coverage of malignant states and its variable correspondence with treatment-associated clearance highlight the importance of moving beyond average drug sensitivity toward cell-state-resolved treatment modeling, providing the rationale for integrating individual-drug vulnerabilities into patient-specific virtual combination therapy coverage.

### 2.5 ScPertComb model: a virtual cell combination model (VCCM) by integrating resistance and stemness of individual cells

Single-drug vulnerability alone does not determine the outcome of combination therapy, as cells resistant to one drug may remain sensitive to another drug of the combination therapy. We therefore extended ScPertSD to ScPertComb, a virtual cell combination model (VCCM) that integrates drug-specific vulnerability predictions to reconstruct patient-specific treatment coverage. Our hypnosis is that for a given combination therapy, cells predicted to be sensitive to at least one drug were defined as therapeutically covered, whereas cells predicted to resist all drugs in a combination therapy were classified as virtual resident states^63–65^. Unlike conventional synergy models, ScPertComb evaluates whether a complete clinical combination therapy collectively covers heterogeneous cellular populations within an individual patient.

Considering treatment-escaping cells may differ with their persistence and patient’s ecosystem, we further incorporated stemness-associated transcriptional characteristics of each cell into their resistant-state. Using healthy bone marrow (BM) as an external reference, we derived a continuous stemness weight (*W_c_*) within each patient’s cellular ecosystem compared to healthy-reference-anchored HSC/MPP. The Combination Residual Score (CRS) was then calculated by aggregating the stemness weights *W_pc_* of all cells that are predicted to resist all drug among a combination therapy (**Fig. 5a**). Thus, CRS represents the predicted stemness-weighted burden that may be associated with drug-escaping cellular states rather than the proportion of resistant cells alone.

**Figure 5.**
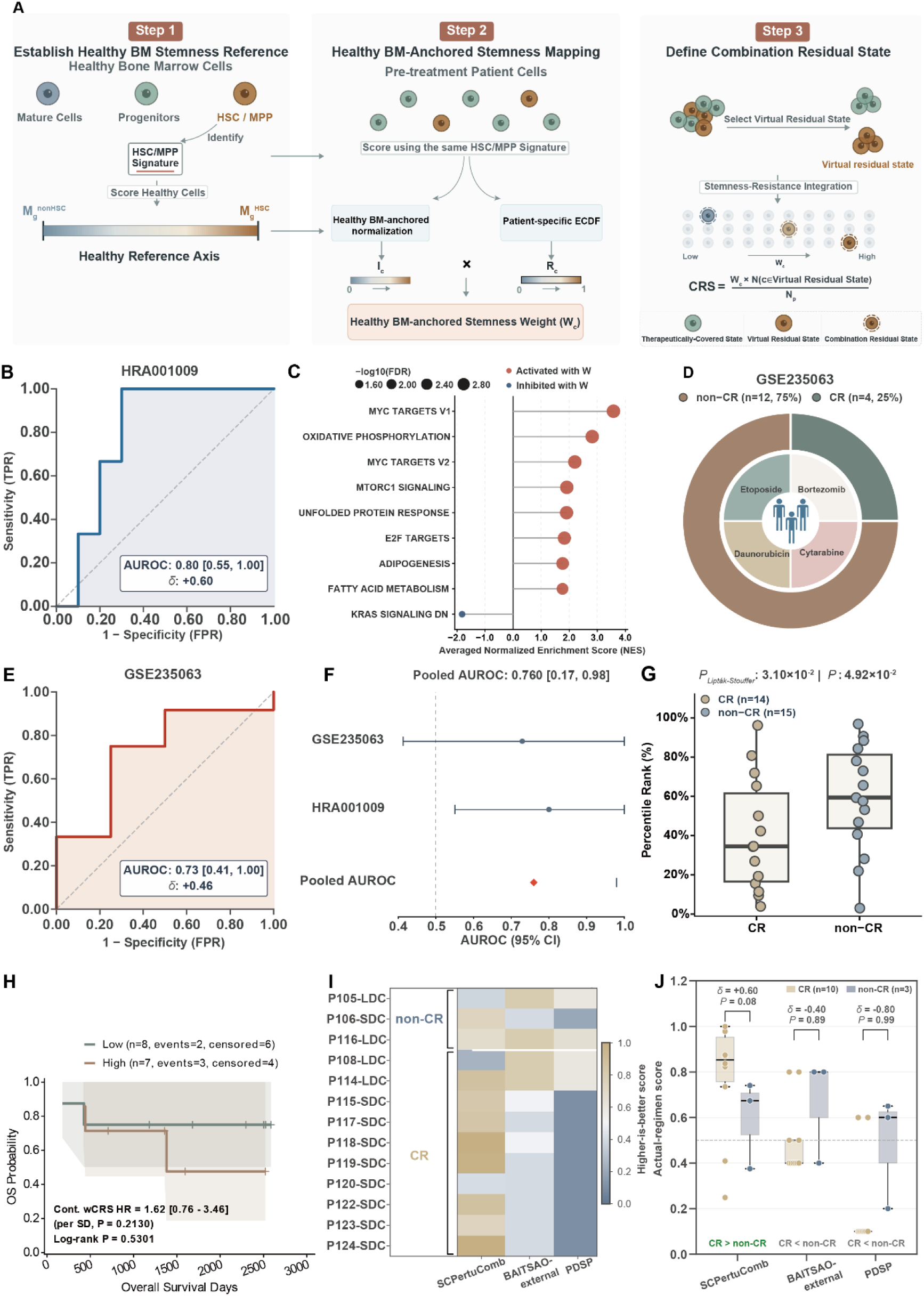
| ScPertComb reconstructs residual cellular burden for clinical outcome stratification in AML. **(A)** Schematic of ScPertComb and calculation of the Combination Residual Score (CRS). A healthy bone marrow reference was first used to derive a stemness-associated feature for pretreatment of patient cells. ScPertComb then identifies cells predicted to resist all drugs of the administered combination therapy and integrates combination therapy-wide resistance with high-stemness states. CRS quantifies the proportion of analyzable pretreatment cells occupying this predicted high-risk residual compartment. **(B)** AUROC estimate for CRS in CR and non-CR patients from the AML main cohort, using CRS values averaged across the LDC_I and LDC_M assumptions. **(C)** Hallmark pathway enrichment analysis of virtual residual states in the AML main cohort, showing pathways associated with healthy BM-anchored W. Only pathways significant in SDC or in both LDC-I and LDC-M are displayed. **(D)** Clinical and treatment characteristics of the independent AML validation cohort GSE235063. **(E)** Discrimination between non-relapsed/censored and relapsed patients in GSE235063 using the predefined ScPertComb configuration. **(F)** Pooled meta-analysis of patient-level CRS scores across all integrated cohorts (N=29), presented as a forest plot. **(G)** Box plot showing the CRS score distribution across the integrated cohorts. **(H)** Kaplan–Meier overall survival curves for the GSE235063 AML cohort (n = 15; one patient excluded due to missing survival data). **(I)** Comparison of the relative rankings assigned by ScPertComb, PDSP and BAITSAO to clinically administered combination therapies in the AML main cohort. For baseline methods, multi-drug combination therapies were approximated from their constituent drug pairs. **(J)** Distributions of predicted combination therapy-response scores by ScPertComb, PDSP and BAITSAO in CR and non-CR patients. Statistical comparisons were performed using one-sided Mann–Whitney U test.

We first evaluated the performance of CRS from ScPertComb model in clinical patients using the AML cohort (ID: HRA001009) as example. Our model shows significant discrimination between non-CR response patients and CR patients, with CR patients showed higher CRS values with an AUROC of 0.80 (95% *CI*, 0.55– 1.00; Cliff’s delta [*δ*] = 0.60; **Fig. 5b**). To assess the robustness of ScPertComb against regimen uncertainty, we further evaluated the subgroup of patients with specific therapy as LDC-I (cytarabine + idarubicin) and LDC-M (cytarabine + mitoxantrone) separately. CRS score from ScPertComb maintained strong discrimination under LDC-M (AUROC = 0.80; 95% *CI*, 0.55–1.00; *δ* = 0.60; **Fig. S3a**), while showing a moderate positive trend under LDC-I (AUROC = 0.73; 95% *CI*, 0.45–1.00; *δ* = 0.47; **Fig. S3b**), with wider confidence intervals reflecting the limited cohort size.

We next examined the biological pathways associated with continuous stemness weighting within predicted residual cellular states. MSigDB Hallmark^66^ gene set enrichment revealed that genes with higher *W_c_* were positively associated with MYC targets V1/V2, oxidative phosphorylation, mTORC1 signaling, unfolded protein response, E2F targets, adipogenesis, and fatty acid metabolism, while inversely associated with KRAS signaling DN (**Fig. 5c**). These results indicate that the proliferative and metabolic pathways tend to co-occur in highly weighted residual states, coupled with a suppression of the KRAS-downregulated gene program. More importantly, we found that identified residual-state-associated pathways were largely preserved across the two different treatment therapies, with the pathway enrichment scores of the LDC-I and LDC-M groups exhibiting significantly correlation (Spearman’s *ρ*=0.97, *P* < 1 × 10⁻^28^; **Fig. S3c**).

Together, these findings support ScPertComb as a feasible framework for translating single-drug vulnerability into a patient-level virtual stemness-weighted residual cellular burden (RCB). RCB is critical to represent virtual treatment coverage of one combinational therapy, ultimately deepening our understanding of clinical response and the molecular characteristics of potentially treatment-escaping cells.

### 2.6 ScPertComb model generalizes across independent AML cohort and demonstrates robust multi-cohort stratification

We next investigated whether the CRS score of ScPertComb could generalize beyond the discovery cohort. The model was evaluated in two independent AML cohorts: a pediatric cohort (ID: GSE235063) comprised of patients treated with bortezomib plus cytarabine, daunorubicin and etoposide (**Fig. 5d**), and an adult cohort (ID: GSE240618) comprised of patients treated with standard “7+3” (cytarabine and idarubicin) or “7+3”-like induction chemotherapy (**Fig. S3d**). After excluding samples containing fewer than 100 cells, 16 patients of GSE235063 were adopted for further investigation, including 4 non-relapsed/censored (CR) and 12 relapsed patients (non-CR). ScPertComb achieved an AUROC of 0.73 in distinguishing CR and non-CR groups (**Fig. 5e**). The second validation cohort comprised 20 adults including 15 patients with CR and 5 with non-CR (**Fig. 5f**). In this cohort, ScPertComb discriminated between CR and non-CR patients with an AUROC of 0.67 (**Fig. S3e**).

We integrated patient-level CRS evaluations across two pediatric cohorts HRA00100965 and GSE235063, comprising 14 CR and 15 non-CR patients in total. To ensure cross-cohort comparability and mitigate potential batch effects, raw patient-level CRS scores were standardized into within-cohort mid-rank percentile ranks prior to pooling. The harmonized pooled analysis yielded an overall AUROC of 0.70 (95% *CI*, 0.50–0.91; **Fig. 5f**). Furthermore, cross-cohort statistical meta-analysis demonstrated significant discriminatory capability between 14 CR and 15 non-CR, as confirmed by both the weighted Lipták-Stouffer (inverse normal) approach^67,68^ and Fisher’s combined probability test^69^ (*P* = 3.10 × 10^−2^ and *P* =4.92 × 10^−2^, respectively; **Fig. 5g**).

Having established the overall cross-cohort predictive power of ScPertComb, we next sought to dissect the contributions of the stemness weight and virtual resident state components in ScPertComb, we performed an ablation study across the three clinical cohorts. In both pediatric cohorts, despite differences in their standalone performance, combining both components yielded optimal patient stratification. In contrast, the stemness weight alone outperformed both the virtual resident state and the full combined model within the adult cohort (**Fig. S3f**).

Beyond evaluating initial treatment response (CR vs. non-CR), we preliminarily explored whether ScPertComb-derived CRS was associated with long-term survival outcomes, though constrained by the limited clinical cohort size. In the AML cohort GSE235063, patients were stratified into high (n = 7) and low (n = 8) groups based on median ScPertComb-derived CRS. Both Kaplan–Meier and univariate Cox regression analyses showed a consistent direction toward poorer overall survival (OS) with higher CRS, although neither reached statistical significance (log-rank P = 0.53; continuous HR per SD = 1.62, 95% CI: 0.76–3.46, P = 0.21; **Fig. 5h**).

Generally speaking, ScPertComb retained consistent discriminatory trends across patients from different cohorts with differences in demographics, treatment regimen, and clinical endpoints. These findings suggest that ScPertComb captures key cellular heterogeneity across distinct AML contexts, holding potential to assist in clinical risk stratification and therapeutic response assessment.

### 2.7 Comparing ScPertComb with existing models by their prioritization for clinical combination therapy

We next asked whether ScPertComb could capture clinically relevant information beyond conventional drug-pair combination models. To achieve this goal, ScPertComb was compared with PDSP^19^ and BAITSAO^70^ as baseline models. In PDSP and BAITSAO model, single-cell RNA data of AML patients were aggregated into pseudo-bulk RNA data. Additionally, combination therapies containing more than two drugs were approximated by averaging their scores of pairwise two drugs.

We continue to take 13 AML patients from HRA00100965 cohort with different combination therapy as example^62^. For patients achieving CR to clinically administered combination therapy, ScPertComb assigned correspondingly higher ranks to this combination therapy. In contrast, for patients achieving non-CR outcomes to same combination therapy, ScPertComb assigned correspondingly lower ranks (**Fig. 5i**). Compared to PDSP and BAITSAO, ScPertComb model showed higher correspondence with clinical response (one-sided Mann–Whitney U test, *P* = 0.08; *δ* = 0.60; **Fig. 5j**).

These findings suggest that ScPertComb, through a combination-therapy-wide cellular coverage strategy, captures cell populations potentially associated with clinical treatment response, whereas conventional drug combination prediction models cannot uncover such populations.

### 2.8 Virtual resistance trajectories reveal cellular molecular signatures associated with therapeutic resistance

Beyond patient stratification, virtual cell response modeling enabled us to investigate potential resistance mechanisms along inferred sensitivity-to-resistance trajectories. We therefore performed predicted drug response-guided pseudotime analysis^71^ to characterize molecular changes along these virtual trajectories.

Using daunorubicin-treated AML as an example, the inferred trajectory showed clear consistent revolution from predicted sensitive to resistant states (**Fig. 6a-b**). More importantly, four dynamic gene clusters were identified with distinct patterns along virtual resistance pseudotime (**Fig. 6c**, details in methods). Along with the trajectory, C3 declined after an early peak, C2 and C4 exhibited transient increases, and C1 progressively increased toward the resistant state. Functional enrichment linked C1 to DNA replication, C4 to cytoplasmic translation and ribosome assembly, C2 to fibroblast proliferation and cellular catabolism, and C3 to chemotaxis and inflammatory regulation (**Fig. 6c**).

**Figure 6.**
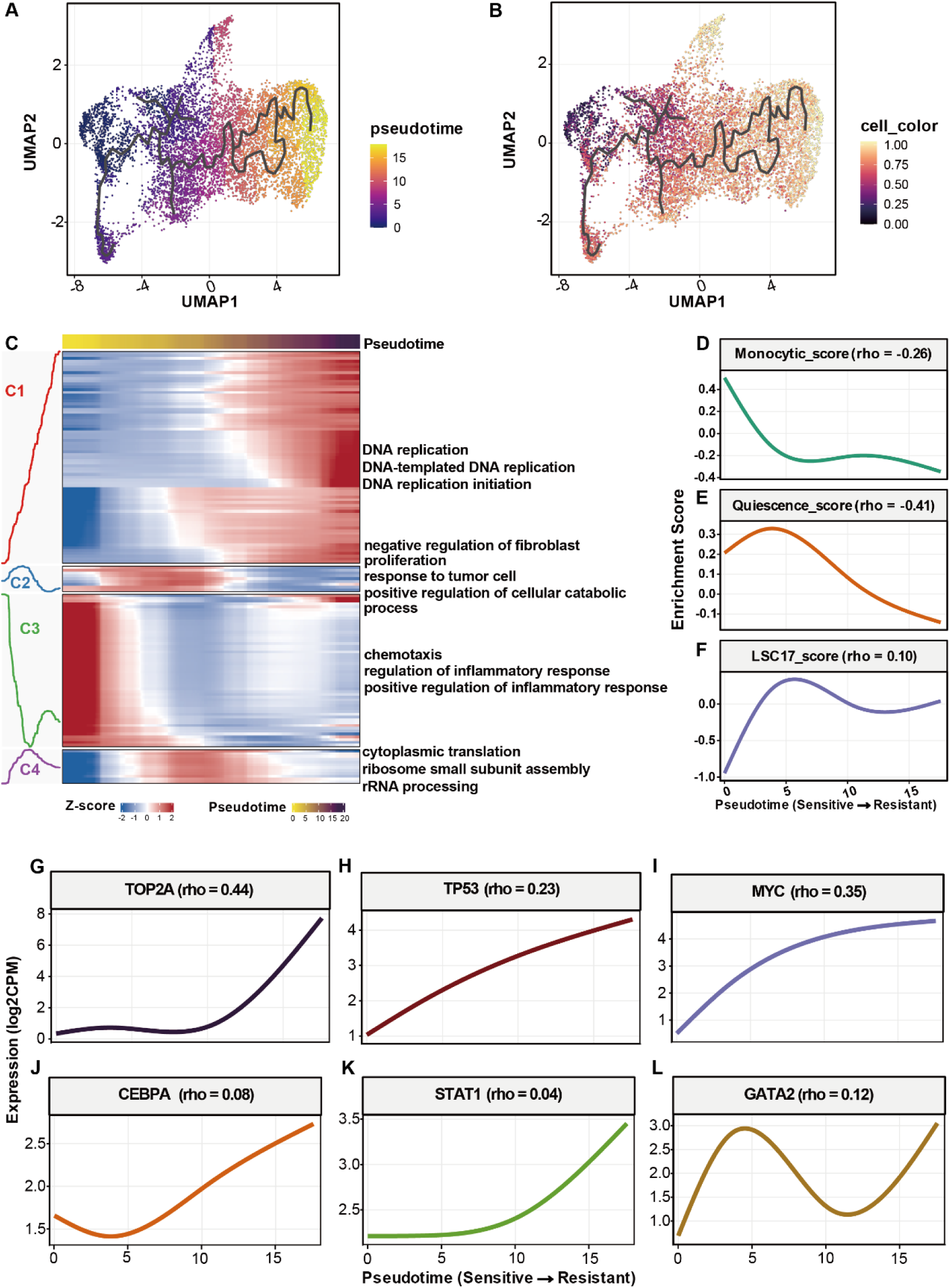
| Virtual resistance trajectories reveal cellular molecular signatures associated with predicted therapeutic escape. **(A)** UMAP feature of AML cells colored by prediction-guided pseudotime along the virtual daunorubicin sensitivity-to-resistance trajectory. **(B)** UMAP feature of the same cells colored by ScPertSD-predicted daunorubicin response. **(C)** Heatmap of dynamic gene-expression clusters varying along virtual resistance pseudotime, together with representative functional annotations. **(D-L)** Representative resistance-associated genes and cellular molecular signatures showing dynamic changes along virtual resistance pseudotime.

To further dissect the dynamic resistance mechanisms, we profiled three predefined signatures capturing therapeutic resistance states: the 17-gene leukemic stem cell score (LSC17)^72^, a quiescence signature^73^ and a monocytic lineage signature^74^. Among these predefined signatures, monocytic and quiescence scores decreased along the trajectory, whereas the LSC17 stemness-associated scores increased before reaching a plateau (**Fig. 6d-f**). LSC17 is a widely validated prognostic signature associated with leukemic stemness in bulk AML samples. For individual genes in these predefined gene signatures, TOP2A showed a positive association with virtual resistance pseudotime (Spearman *ρ* = 0.44), accompanied by changes in TP53, MYC, CEBPA, STAT1 and GATA2 (**Fig. 6g-l**). Notably, TOP2A is recognized as the primary molecular target of daunorubicin^75^, and its overexpression is widely associated with disease progression and poor prognosis across multiple malignancies^76^.

Together, these results demonstrate the association between drug resistance of AML patients to daunorubicin may root from variation in proliferative, translational, inflammatory and stemness-related pathways. Importantly, although the inferred trajectories do not establish temporal progression or causal resistance mechanisms, they demonstrate how cell-resolved virtual treatment landscapes can generate mechanistic hypotheses about the molecular characteristics of potentially drug resistance states.

## 3. Discussion

Precision combination therapy requires more than identifying drugs that are individually active or synergistic in experimental models. In heterogeneous cancers, the clinically relevant question is whether a combination therapy collectively covers the malignant cell states present in an individual patient and which populations remain beyond that coverage. Here, we developed ScPertComb as a cross-scale computational framework for this problem. Rather than reconstructing the complete post-perturbation transcriptome, ScPertComb focuses on a complex factor relevant to clinically response via the artificial intelligence virtual cell (AIVC) prediction. To be specific, this paradigm predicts which patient-specific cellular states are vulnerable to, or escape from, therapeutic intervention. By transferring pharmacogenomic supervision from cancer cell lines to patient single-cell ecosystems and integrating predictions across a combinational therapy, ScPertComb shifts combination modeling from drug interaction toward virtual treatment coverage and residual cellular risk.

One of advantage of ScPertComb is across different scales via multimodal feature integration. Pharmacogenomic screens are rich in response labels but limited in patient-specific context, whereas clinical single-cell datasets resolve cellular heterogeneity but rarely contain matched perturbation measurements. Drug-specific network features consistently provided stronger predictive information than generic transcriptomic features, indicating that transferable signals are concentrated in biologically connected, drug-relevant programs. Perturbation-state features further improved several network-anchored models, whereas single-cell foundation-model features were weak in isolation but contributed complementary value when combined with drug-specific priors. These findings support biologically anchored multimodal integration rather than assuming that large pretrained features are sufficient for therapeutic-response prediction.

More importantly, ScPertComb proposed a strategy that captured drug response at single cellular landscape rather than whole patient-level. Conventional combination models quantify synergy, but synergy is not equivalent to therapeutic coverage. A synergistic pair may still leave clinically important malignant states untreated, whereas drugs with modest pairwise interaction may provide broad coverage when their vulnerabilities are complementary. Therefore, ScPertComb defines cells vulnerable to at least one drug among combination therapy as therapeutically covered and cells predicted to resist all drugs as virtual residual states. In this way, ScPertSD model represent heterogeneity across patients, drugs and malignant differentiation states, while distinguishing predicted effects on malignant and non-malignant compartments. This strategy provides a cell-state-level rationale for combination therapy, suggesting that different drugs may contribute complementary coverage. Pretreatment vulnerability profiles also showed cell-type-dependent correspondence with treatment-associated changes in cellular abundance^77,78^.

However, the clinical relevance may depend on both the abundance and stemness state of virtual residual cells. ScPertComb therefore integrates predicted single-cell drug resistance with cell-intrinsic stemness. The LSC17 signature is a widely validated prognostic signature associated with leukemic stemness in bulk AML samples^79,80^. While developed and validated primarily for patient-level prognostic stratification, this signature may not directly reflect intrinsic leukemic stemness when evaluated at single-cell resolution^81^. To address this limitation, we introduced a stemness reference axis anchored to normal hematopoiesis, providing a shared physiological scale across patients to quantify leukemic cell stemness relative to mature normal cells. Through further downstream analysis, we found that proliferative and metabolic pathway play an important role in the response of AML to front-line drugs, which is consistent with previous studies implicating proliferative and OXPHOS-related program in AML treatment resistance, relapse and prognosis^82,83^. These findings suggest that ScPertSD model is explainable model, helping to capture a biologically distinct phenotype with molecular features linked to AML treatment resistance and adverse outcomes. Nevertheless, stemness reference axis-based method only captures physiological stemness and does not explicitly account for disease-specific oncogenic alterations. Future models could integrate this physiological reference with AML-specific driver alterations to more comprehensively characterize high-risk residual leukemia.

Additionally, ScPertComb has other limitations. Fo instance, we only taken combinational sensitivity coverage for individual drugs into consideration without pharmacokinetics, dose, treatment sequence, drug–drug interactions or molecular synergy. Also, to transfer supervision from cancer cell lines to patient cells, differences in lineage, microenvironment, dose and assay context also play important role and need to be considered in future^84–86^. Furthermore, we only used AML as a case study in the present work. When extending ScPertComb to solid tumors, disease-specific definitions of high-risk residual states should be redefined, potentially incorporating epithelial–mesenchymal plasticity, hypoxia, spatial niches and tumour-specific developmental programs^87–94^. Notably, the full ScPertComb model performed worse in the adult AML cohort than in the pediatric AML cohorts, whereas the stemness weight alone outperformed the combined model in adult patients. We speculate that ScPertComb’s predictive performance in AML is age-dependent, with stemness playing a more prominent role in adult patients. Additional clinical single-cell data will be needed to test this hypothesis.

In summary, ScPertComb translates experimental pharmacogenomic knowledge into patient-specific virtual treatment response. Rather than a conventional synergy score, ScPertComb focuses on which cellular states a combination therapy is predicted to cover and which high-risk states it may leave behind by single-cell vulnerability prediction. This conception provides a step toward patient-specific virtual intervention prediction for precision combination medicine.

## 4. Methods

### 4.1 Cell-line pharmacogenomic datasets

Bulk transcriptomic profiles and drug-response measurements were obtained from the Broad Institute DepMap resource^54^ and the PRISM Repurposing Secondary Screen^9^. Drug response was represented by the area under the dose–response curve (AUC) across eight doses, with lower AUC indicating greater sensitivity. RNA-sequencing expression values were analyzed as log₂ (TPM + 1). After matching expression and response profiles, the training set comprised 863 cancer cell lines across 69 cancer types and 76 drugs. Drugs with fewer than 350 labelled cell lines were excluded.

### 4.2 Drug-specific pharmacogenomic network features

Drug-specific network features were constructed to capture pharmacologically relevant gene programs associated with variation in drug response. For each drug, Pearson correlations were calculated between gene expression and AUC across labelled cell lines. Correlation coefficients were Fisher *z*-transformed^95^ and standardized by their corresponding standard errors. Positively and negatively associated genes were selected using an adaptive thresholding procedure. Genes occurring above the 95th percentile of the cross-drug association-frequency distribution were removed to reduce non-specific signals shared across multiple drugs.

Drug-associated genes were subsequently mapped onto the human protein–protein interaction network from STRING^96^. Reactome pathway enrichment was used for functional annotation. HotNet was applied to identify densely connected response-associated subnetworks, followed by DIAMOnD^97^ to expand and refine network modules. The resulting drug-specific gene modules were stored in GMT format and used to define network-anchored expression features.

To prevent information leakage, drug-response association testing, network construction, and network-based feature selection were performed independently within the training partition of each cross-validation fold. The resulting gene modules were then applied unchanged to the corresponding held-out samples.

### 4.3 Cellular-context transcriptomic features

Two complementary strategies were used to represent cellular context independently of drug-specific network priors.

First, standardized cell-line expression profiles were encoded using a symmetric fully connected autoencoder. The model was optimized using mean squared error (MSE) loss and the Adam optimizer for 60 epochs. A 256-dimensional feature was extracted from the bottleneck layer and used as the sample-level transcriptomic feature.

Second, pretrained single-cell foundation models, including scGPT^50^, scBERT^51^, tGPT^52^, UCE^53^ and scFoundation^14^, were used to generate generalized transcriptomic features. Expression profiles were converted to the input format required by each model and mapped to the corresponding gene vocabulary. Fixed-dimensional sample features were extracted according to the model-specific implementation. For models returning gene-level features, a sample-level feature was obtained by averaging features across detected genes that matched the corresponding model vocabulary.

### 4.4 Perturbation-informed state features

Drug-induced transcriptional states were inferred using ST-Tahoe, a pretrained Transformer-based state-transition model. Standardized baseline expression profiles restricted to 2,000 highly variable genes were provided as cellular input states. After matching drugs to the ST-Tahoe-supported perturbation set, 33 of the 76 drugs were retained for analyses involving perturbation-state features.

For each supported drug *j* and cellular context *c*, ST-Tahoe generated a predicted post-treatment state from the corresponding baseline profile. The perturbation response was represented as

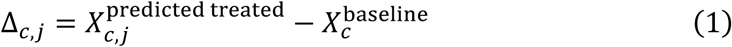

The resulting delta-expression matrices were standardized and reduced by principal component analysis, with the first 100 principal components retained as perturbation-informed features. These features were treated as predicted treatment-state information complementary to, rather than substitutes for, experimentally measured drug-response labels.

Drug-induced perturbation states were inferred using ST-Tahoe, a pretrained Transformer-based state-transition model trained on standardized cell-line expression profiles with 2,000 highly variable genes as input features. After matching to the ST-Tahoe-supported drug set, 33 drugs were retained. For each drug, the model took baseline expression as the input state and generated the drug-treated state as output; transcriptional responses were quantified as Δ = predicted treated state − baseline state, and the resulting delta-expression matrices were standardized and reduced to the first 100 principal components.

### 4.5 Multimodal integration and ScPertSD modeling

ScPertSD was designed to integrate drug-specific pharmacological information with cellular-context features for cross-scale single-drug vulnerability prediction. Feature matrices were aligned by cell-line identifier and concatenated across matched samples, with modality-specific prefixes retained to preserve feature provenance. Network-containing scenarios used expression features restricted to the corresponding drug-specific network modules. Autoencoder, foundation-model, and perturbation-state features were incorporated according to a prespecified modality-combination grid.

An independent regression model was trained for each drug using experimentally measured AUC as the response variable. Five-fold cross-validation was used for model selection. Standardization, supervised feature selection, and drug-specific network derivation were restricted to the training partition of each fold and subsequently applied to the held-out partition.

Candidate feature-selection methods included LASSO^98^, tree-based selection^99^, recursive feature elimination^100^ with cross-validation and no feature selection. Candidate estimators included regularized linear models^101^, Bayesian^102^ and robust regression^103^, tree ensembles^104^, gradient boosting^105^, support-vector regression^106^, neural networks^107^ and a dummy baseline.

Regression performance was quantified using MSE^108^, R²^109^, Pearson^110^ and Spearman correlations^111^. For classification-based evaluation, continuous drug-response measurements were converted into sensitive and resistant classes using the prespecified median-based strategy, and discrimination was evaluated using AUROC. Metrics were averaged across cross-validation folds. Mean AUROC was used as the primary model-selection criterion when classification evaluation was available; otherwise, mean MSE was used. The selected pipeline for each drug was subsequently retrained using all available labelled cell lines before downstream single-cell inference.

### 4.6 Composite assessment of feature performance

The relative performance of individual and multimodal features was summarized using entropy-weighted TOPSIS^55,56^ , followed by multiplicity-adjusted bootstrap tilting (MABT)^57^-guided shrinkage analysis. For each drug, a feature-by-metric matrix was constructed from AUROC, *R²*, correlation, MSE and correlation *P* value. Benefit metrics were positively min–max normalized, whereas cost metrics were inversely normalized. Entropy-based weighting quantified the relative information contribution of individual metrics, and TOPSIS generated a composite performance score for each feature scenario.

Cross-drug robustness was evaluated using MABT with 2,000 bootstrap iterations^57^. This procedure estimated multiplicity-adjusted lower-bound performance while accounting for sampling uncertainty and simultaneous comparisons among alternative features. Single-modality and multimodal scenarios were evaluated separately.

### 4.7 Lineage-tracing evaluation of cross-context vulnerability prediction

Single-cell lineage-tracing datasets were used as an orthogonal evaluation of whether pretreatment ScPertSD vulnerability estimates were associated with experimentally observed post-treatment survival.

GSE223003^60^ contains ReSisTrace measurements from multiple drug treatments. We analyzed Kuramochi ovarian cancer cells treated with olaparib, as this agent was included in the model’s drug prediction library. Barcoded cells were synchronized and separated after cell division; one fraction underwent pretreatment scRNA-seq, whereas the paired fraction was treated with olaparib. Surviving clones were recovered and linked to their pretreatment sister cells using lineage barcodes. ScPertSD was applied exclusively to pretreatment profiles and predicted vulnerability states were compared with lineage-defined survival outcomes.

GSE279162^61^ contains clonal barcoding and single-cell transcriptomic profiles of WM989 melanoma cells subjected to multiple targeted therapies. Specifically, conditions treated with dabrafenib and trametinib were analyzed, as both agents were included in the model’s drug prediction library. ScPertSD was applied to untreated baseline cells, and predicted vulnerabilities were compared with subsequent clone-level treatment outcomes.

For both datasets, continuous ScPertSD predictions were dichotomized using the within-dataset median to maintain consistency with the primary single-cell analysis. Because these experiments differed from the pharmacogenomic training data in cellular background, assay platform, and treatment context, they were treated as cross-context evaluations rather than direct matched-domain validation.

### 4.8 AML single-cell cohorts and clinical endpoints

Three publicly available AML single-cell cohorts were analyzed together with an independent healthy bone marrow (BM) reference.

The AML main cohort comprised 13 pediatric AML patients from the National Genomics Data Center (HRA001009^62^). Nine patients received standard-dose cytarabine, daunorubicin, and etoposide (SDC), whereas four received low-dose cytarabine (LDC) in combination with idarubicin or mitoxantrone, designated LDC-I (cytarabine + idarubicin) and LDC-M (cytarabine + mitoxantrone). Clinical outcomes included complete response (CR; *n* = 10) and partial response (PR; *n* = 3). For four LDC-treated patients whose metadata did not distinguish idarubicin from mitoxantrone, two scenarios were evaluated independently: all four patients assigned to LDC-I, and all four patients assigned to LDC-M. For patient-level analyses, the two CRS values obtained for each patient under the two scenarios were averaged, so that every patient contributed a single independent observation. For pathway-level analyses, normalized enrichment scores were averaged across the two scenarios for each pathway, as described below.

Validation cohort (GSE235063^113^) comprised 17 newly diagnosed pediatric AML patients treated with bortezomib plus cytarabine, daunorubicin, and etoposide. These samples were derived from an initial pool of 75 specimens by retaining pre-treatment diagnostic bone marrow aspirates with documented follow-up whose induction regimens were fully covered by the model’s drug prediction library. The native clinical endpoint distinguishing censored/non-relapsed ( *n* = 4) from relapsed (*n* = 13) samples was retained for downstream research.

The healthy BM reference cohort (GSE120221^114^) contained single-cell RNA-sequencing profiles from 20 healthy adult donors and was used to derive the healthy-reference-anchored stemness feature.

### 4.9 Single-cell preprocessing and annotation

Each cohort was processed independently to minimize platform-specific effects before downstream patient-level analysis. For HRA001009^62^, quality control followed the criteria defined in the original study: cells with less than 500 UMIs, less than 200 detected genes, mitochondrial-read proportions of at least 15%, or Scrublet-predicted doublets were removed. Cell identities and malignant/non-malignant annotations were adopted directly from the annotations provided by Zhang et al.^62^ For GSE235063^113^, cells with fewer than 500 UMIs, less than 200 detected genes, mitochondrial-read proportions greater than 15%, or predicted doublets were excluded according to the corresponding dataset-specific preprocessing criteria. Samples retaining fewer than 100 cells after cell-level QC were excluded from downstream analysis.

For GSE120221^114^, cells with fewer than 200 detected genes, fewer than 500 UMIs, mitochondrial-read proportions greater than 15%, or Scrublet-predicted doublets were removed.

### 4.10 Virtual treatment coverage and predicted resistance state for each cell as virtual residual state

ScPertComb integrates single-drug vulnerability predictions across all drugs within a patient’s administered combination therapy to reconstruct virtual treatment coverage at single-cell resolution. For a regimen of combination therapy *r*, the combination therapy-wide resistance state of cell *c* was defined as

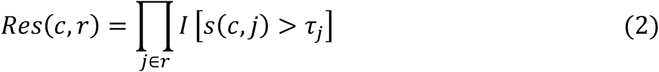

where *s*(*c*, *j*) denotes the drug-response AUC predicted by ScPertSD for drug *j*, *τ_j_* is the corresponding resistance threshold, and *I*(⋅) is the indicator function. Higher predicted AUC values indicate lower drug sensitivity. Cells with *Res*(*c*, *r*) = 1 were predicted to resist all drugs in combination therapy and defined as virtual residual states, whereas cells with *Res*(*c*, *r*) = 0 were considered therapeutically covered by at least one drug. This formulation quantifies complementary cellular coverage rather than pharmacological synergy between constituent drugs.

### 4.11 Construction of the stemness gene signature from healthy bone marrow

To establish an unbiased quantitative stemness baseline, a healthy human bone marrow reference atlas was curated and partitioned into HSC/MPP and non-HSC/MPP compartments based on annotations from Zhang et al^62^. Raw count matrices were normalized to counts per million and log_2_(*CPM* + 1)-transformed.

Genes detected in >10% of cells in either compartment were retained. Candidate genes positively enriched in HSC/MPPs were initially screened using Wilcoxon rank-sum tests with Benjamini–Hochberg correction (*P_adj_* < 0.05). Genes were further prioritized based on their effect size (average log_2_ *fold change*, *ES_g_*) and compartment-specific median expression shifts (*d_g_*):

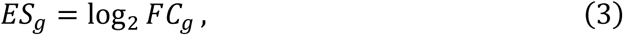

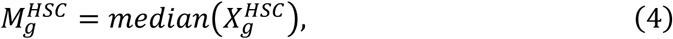

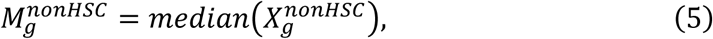

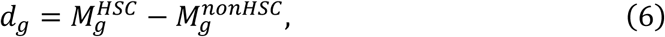

where 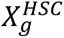 and 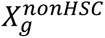 represent log_2_ (*CPM* + 1) expression values in HSC/MPP and non-HSC/MPP cells, respectively. The core stemness signature *G* was defined by retaining genes satisfying both *ES_g_* > 2.0 and *d_g_* > 0.

### 4.12 ScPertComb model: a virtual cell combination model (VCCM) by Combination Residual Score

To quantify the residual stemness burden of cells residing in the virtual residual state under multi-drug combination chemotherapy, ScPertComb model was constructed by formulating the **Combination Residual Score (CRS).** In detail, the patient-level Combination Residual Score (*CRS_p_*) for patient *p* is defined as:

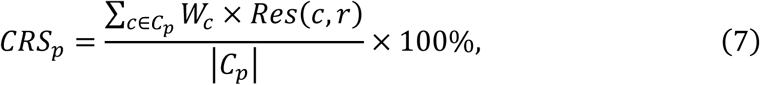

where *C_p_* is the set of all analyzed single cells in patient *p*. |*C_p_*| is the total number of cells. *Res*(*c*, *r*) denotes the combination therapy-wide resistance state of cell *c*.

*W_c_* represents continuous stemness weight at single-cell resolution by integrating an absolute abundance intensity (*I_c_*) and intra-patient relative position intensity (*R_c_*). The continuous stemness weight (*W_c_*) of cell *c* is defined as:

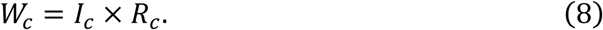

#### Absolute abundance intensity (*I_c_*)

*I_c_* is the absolute abundance intensity of each patient cell relative to the healthy bone marrow reference atlas. For any single cell *c* from a patient, its normalized expression was calculated based on the stemness gene signature *G* and healthy reference anchors, followed by truncation at zero to eliminate baseline background noise from differentiated states. Accordingly, *I_c_* is defined as the arithmetic mean of the normalized scores across all genes in *G*:

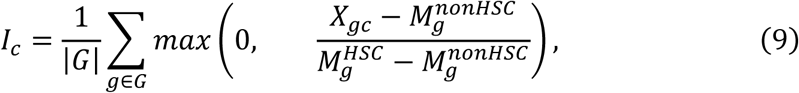

where *G* respresents the set of stemness signature genes. |*G*| denotes the total number of genes in *G* . *X_gc_* is the log_2_(*CPM* + 1) expression of gene *g* in cell *c* . 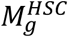 and 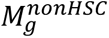 represent the median expression values of gene *g* in healthy HSC/MPP and non-HSC/MPP reference populations, respectively.

#### Intra-patient relative position intensity (*R_c_*)

To mitigate the technical artifacts arising from extreme dropout sparsity and library-depth heterogeneity in single-cell data, we evaluated cell-level stemness using the UCell^115^ algorithm (based on the Mann-Whitney *U* statistic, with parameter maxRank = 1500) rather than simple mean expression. Subsequently, an empirical cumulative distribution function (ECDF) transformation was applied independently within each patient sample to determine the relative hieraechical position of cell *c*:

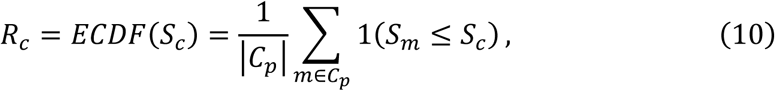

where *S_c_* denoted the UCell score of the target cell *c*, *S_m_* is the UCell score of cells *m* from the same patient, *C_p_* represents the set of all analyzed single cells in patient *p* , |*C_p_*| is the total cell count for that patient, and 1(·) is the indicator function.

### 4.13 Clinical discriminative performance and cross-cohort integration of ScPertComb

#### Evaluation of discriminative performance within cohorts

To assess the discriminative performance of the CRS (CR versus non-CR), we computed the area under the receiver operating characteristic curve (AUROC), estimating 95% confidence interval (*CI*)using DeLong’s method. Between-group differences were assessed by the Wilcoxon rank-sum test. Cliff’s delta was used as a non-parametric effect size measure.

#### Cross-cohort integration and meta-analysis

To evaluate the overall cross-cohort association and statistical power of the CRS, we both pooled cohort integration and performed a multi-cohort meta-analysis using the sample-size square-root-weighted Lipták-Stouffer Z-score method^67,68^.

To mitigate statistical confounding across multi-center single-cell datasets arising from disparate sequencing platforms and heterogeneous case-mix proportions, raw patient CRS values were independently mapped to within-cohort mid-rank percentile ranks:

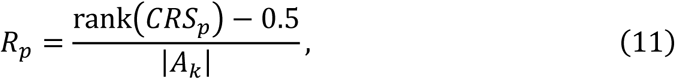

where *A_k_* denotes the set of all patients in cohort k, |*A_k_*| is the total number of patients in that cohort, rank(*CRS_p_*) average rank of target patient $p$ within cohort k. The harmonized percentiles were subsequently pooled across cohorts to determine the aggregate AUROC as described above.

In parallel, to evaluate cross-cohort significance at the study level, we used the weighted Lipták-Stouffer (inverse normal) approach^67,68^:

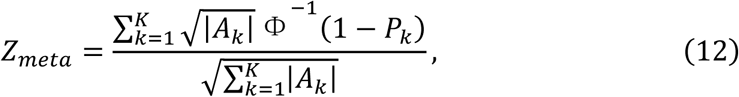

where *P_k_* denotes the one-sided Wilcoxon rank-sum test P-value for cohort k, and Φ^−1^ represents the standard normal quantile function. Additionally, Fisher’s combined probability test^69^ was performed for orthogonal validation.

### 4.14 ScPertComb -associated biological analyses

To identify biological pathways associated with the high-risk residual cellular burden in the AML main cohort, we analyzed virtual-residual-state cells from this cohort. For each virtual-residual-state cell, the healthy bone marrow-anchored stemness weight *W* was defined as described above. Genes were ranked by the Spearman correlation between their log-normalized expression and *W* across predicted residual cells. To avoid circularity, the 40 healthy bone marrow-anchored axis genes used to construct *W* were excluded from the ranking, and only genes expressed in at least 5% of residual cells were retained. Hallmark gene sets (MSigDB, category H)^66,74^ were used for pathway enrichment analysis. Normalized enrichment scores (NES) from the LDC-I and LDC-M assumptions were averaged for each pathway and used to rank activated and suppressed pathways. Pathways were considered significant only if the false discovery rate was below 0.05 under both LDC assumptions.

To assess whether the *W* associated biological pathways were robust to anthracycline uncertainty, we compared normalized enrichment scores for all Hallmark pathways between the LDC-I and LDC-M assumptions by Spearman correlation.

### 4.15 Clinical survival validation of ScPertComb

Prior AUROC analyses indicated that the CRS holds potential to discriminate clinical response, with a higher proportion of non-CR outcomes observed in the high-CRS group, suggesting an association between elevated CRS and adverse prognosis. Guided by this directional trend, we further performed survival analysis in the GSE235063 cohort to vaslidate the association between the CRS and Overall survival (OS).

Patient-level CRS scores were z-score standardized for continuous modeling and stratified into *CRS*_High_ and *CRS*_Low_ groups using the cohort median as the cutoff. Overall survival (OS) was defined as the time from diagnosis to death from any cause or last follow-up. Survival curves were estimated using the Kaplan-Meier method and compared between groups using the two-sided log-rank test. Hazard ratios (HRs) and 95% confidence intervals (CIs) were estimated from univariate Cox models for continuous (per 1-SD) and dichotomized (*CRS*_High_ and *CRS*_Low_) CRS. Proportional hazards assumptions were verified using Schoenfeld residuals, and all tests were two-sided. Patients lacking complete overall survival (OS) or follow-up records were excluded from survival analyses.

### 4.16 AML cell-state and clinical-response analyses

For single-drug analyses, predicted sensitive fractions were compared between malignant and non-malignant compartments using Fisher’s exact test, with odds ratio (*OR*) used to quantify relative selectivity. Because individual cells are nested within patients, cell-level significance tests were interpreted descriptively rather than as independent patient-level inference. Patient-level uncertainty was additionally evaluated by bootstrap resampling patients rather than individual cells.

To evaluate concordance between pretreatment vulnerability and treatment-associated changes in cellular composition, the clearance delta for each cell state was calculated as

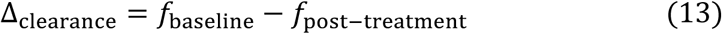

where *f*denotes the relative abundance of a given malignant cell state within the malignant compartment. Spearman correlation was used to compare predicted single-drug-sensitive fractions with combination therapy-associated depletion. Cell states were included only if they had ≥ 10 cells at baseline and accounted for ≥ 1% of malignant cells at baseline. Drug–cell-state combinations were required to be represented in ≥ 6 patients. Because all patients received multi-drug therapy, these analyses were interpreted as associations between pretreatment drug-specific vulnerability and combination therapy-associated cellular depletion rather than causal effects of individual drugs.

### 4.17 External validation of residual cellular burden

The ScPertComb configuration used in the AML main cohort was applied to GSE235063^113^ and GSE240618 without additional parameter optimization. AUROC was used to quantify discrimination between the favorable and unfavorable native clinical endpoints of each cohort. Ninety-five percent confidence intervals were estimated by patient-level bootstraps using 2,000 replicates.

### 4.18 Benchmarking single-drug vulnerability and combination therapy prioritization

ScPertSD was compared with scDEAL^16^ and LEAP^59^ for single-drugs response prediction using matched pharmacogenomic inputs, train–test partitions, and evaluation metrics.

At the combination therapy level, ScPertComb was compared with PDSP and BAITSAO. Patient single-cell expression profiles were averaged to construct pseudo-bulk inputs where required by PDSP. For combination therapies containing three drugs, all constituent drug-pair scores were calculated and averaged for baseline methods; two-drug combination therapies were represented by their direct pair score.

For each method, the clinically administered combination therapy was ranked among candidate combination therapies containing the same number of drugs, and its percentile rank was recorded. Because PDSP and BAITSAO estimate combination effects whereas ScPertComb quantifies cell-state treatment coverage, this analysis was treated as an external combination therapy-prioritization benchmark rather than a direct comparison of equivalent model outputs.

### 4.19 Virtual resistance trajectory analysis

Prediction-guided trajectory analysis was performed using Monocle 3^71^ to characterize molecular signatures associated with the virtual sensitivity-to-resistance landscape. The 2,000 most variable genes were used for principal component analysis, and the first 50 components were retained. Inter-patient variation was corrected using the alignment algorithm implemented in Monocle 3^71^. Cells were subsequently embedded with UMAP, and a principal graph was fitted.

For each drug, trajectory orientation was defined using cells with the lowest predicted resistance as roots. Because trajectory orientation was explicitly informed by ScPertSD predictions, associations between pseudo-time and predicted resistance were considered internal quality-control measures rather than independent validation of the response model.

Generalized additive models with shrinkage smoothing splines were fitted to identify genes and cellular programs varying along virtual resistance pseudo-time. Smoothing parameters were estimated by restricted maximum likelihood, and significance of smooth terms was assessed using F-tests. Spearman correlations with pseudotime were additionally calculated. Prespecified features included DNA-damage-response programs, translation-related programs, cellular stress responses, LSC17, quiescence and myeloid-state signatures, drug mechanism-associated genes, and transcriptional regulators.

These trajectories were used for mechanistic hypothesis generation and were not interpreted as direct evidence of temporal evolution from drug-sensitive to drug-resistant cells.

### 4.20 Statistical analysis and reproducibility

Analyses were performed using Python 3.8.5^116^ and R 4.3.1^117^. Two-sided statistical tests were used unless a directional alternative was specified as *a priori*. Fisher’s exact test was used for descriptive comparisons of predicted sensitivity between malignant and non-malignant cells. Patient-level group comparisons were performed using Mann–Whitney U or permutation tests, as appropriate, and effect sizes were quantified using Cliff’s *delta*.

AUROC and area under the precision-recall curve (AUPRC) were used to quantify binary discrimination. Multiple comparisons were controlled using the false discovery rate (FDR)^118^. Exact *P* values, numbers of biological independent samples or patients, statistical test direction, and multiple-testing procedures are reported in the corresponding figure legends. Figures were generated using Scanpy, Matplotlib, Seaborn, and ggplot2.

## Acknowledgments

This work was supported by the Young Scientists Fund of the National Natural Science Foundation of China Grants (82405199) and Jiangsu Province Science Foundation for Youths (BK20231024).

## Author’s contributions

Conceptualization, Y.W.; investigation, F.Z., C.Y.; resources, F.Z., C.Y; software and formal analysis, F.Z., C.Y; writing—original draft, Y.W., F.Z., C.Y.; writing—review and editing, Y.W., F.Z.; and funding acquisition, Y.W.

## Data and code availability

All datasets analyzed in this study are publicly available from DepMap/PRISM^9,54^, the National Genomics Data Center and the Gene Expression Omnibus under the accessions listed above. Source code, trained model configurations and reproducible analysis notebooks will be made available upon publication.

---

**Fig. S1.**
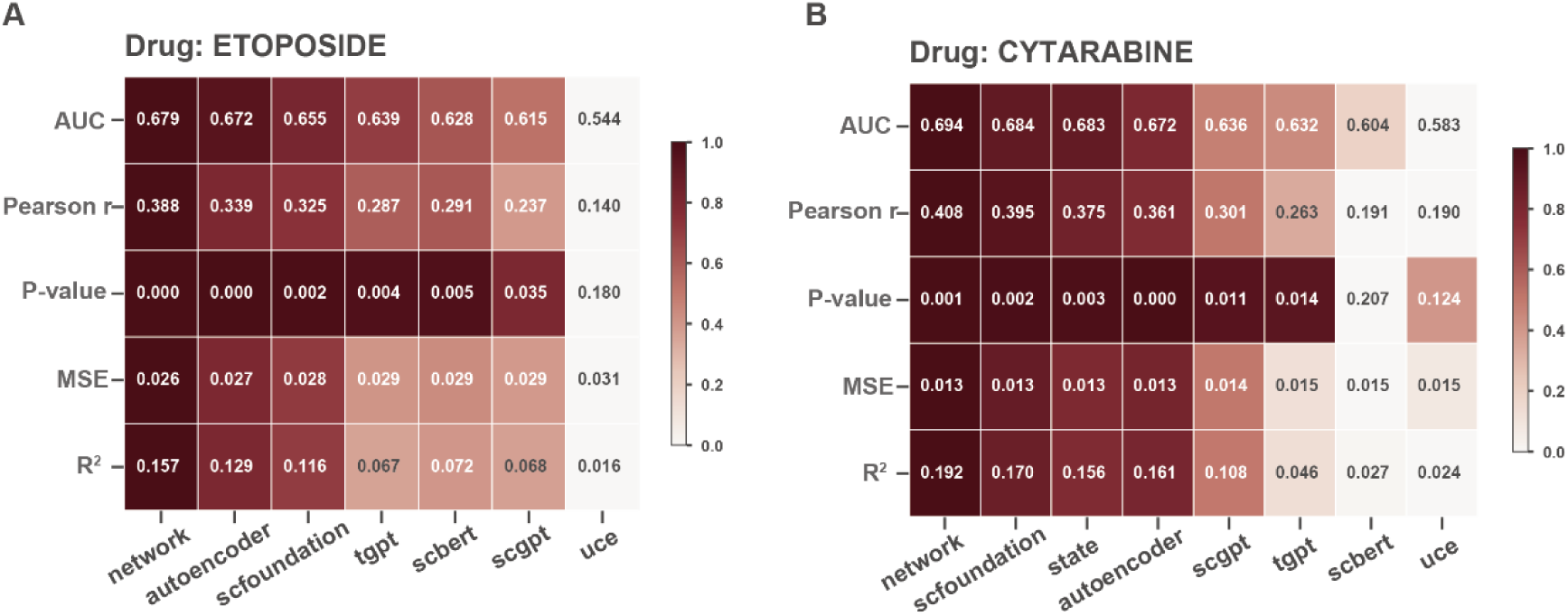
| Performance of ScPertSD across drugs and feature features. (A-B) Performance of the 8 representative single features for **(A)** etoposide and **(B)** cytarabine response prediction across five evaluation metrics: AUROC, *R*^2^ , Pearson *r*, Pearson correlation *P*value and MSE.

**Fig. S2.**
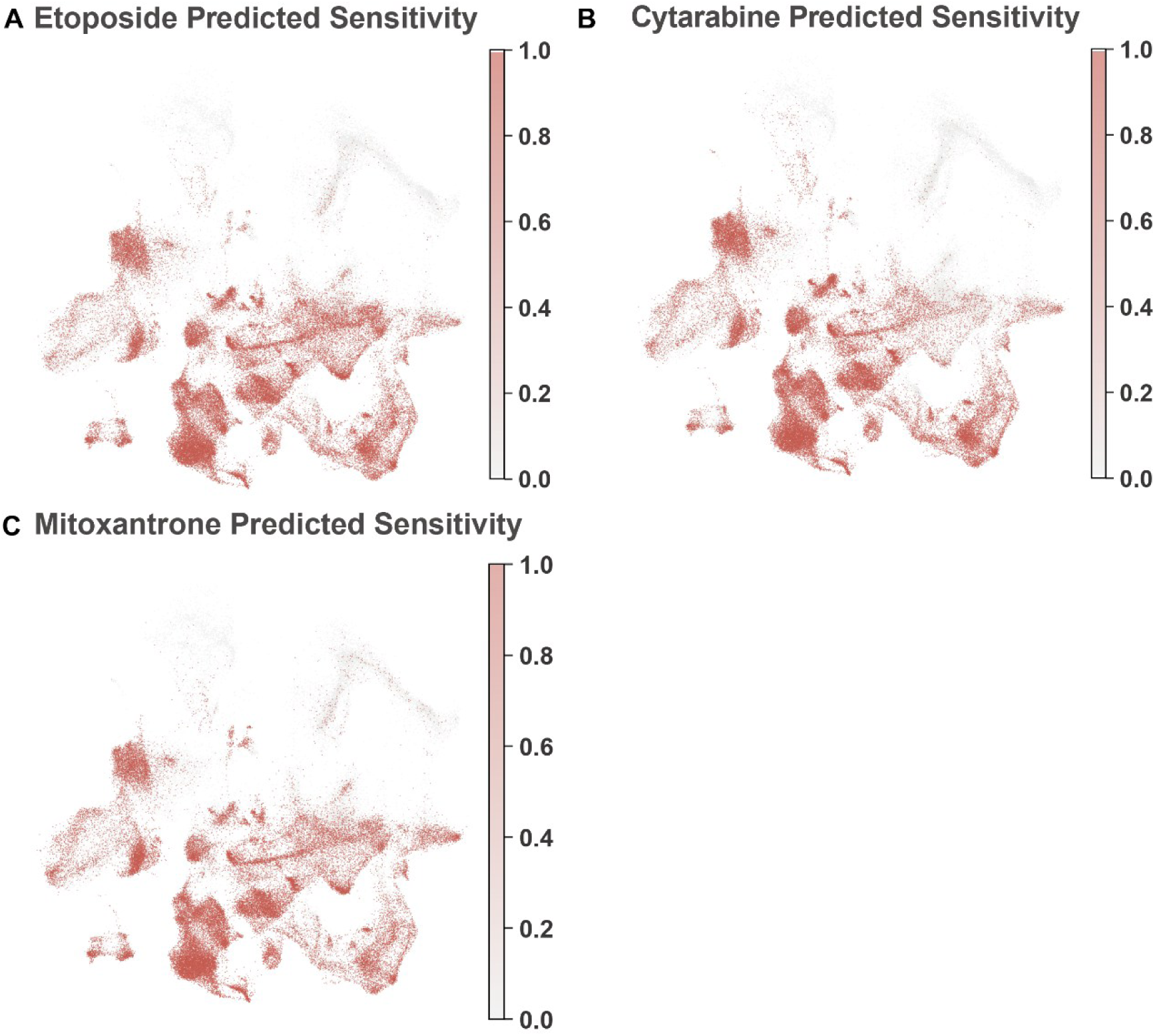
| Cell-resolved ScPertSD predictions across additional AML treatment contexts. (A-C) UMAP features of AML cells colored by ScPertSD-predicted drug- response scores for **(A)** etoposide, **(B)** cytarabine and **(C)** mitoxantrone.

**Fig. S3.**
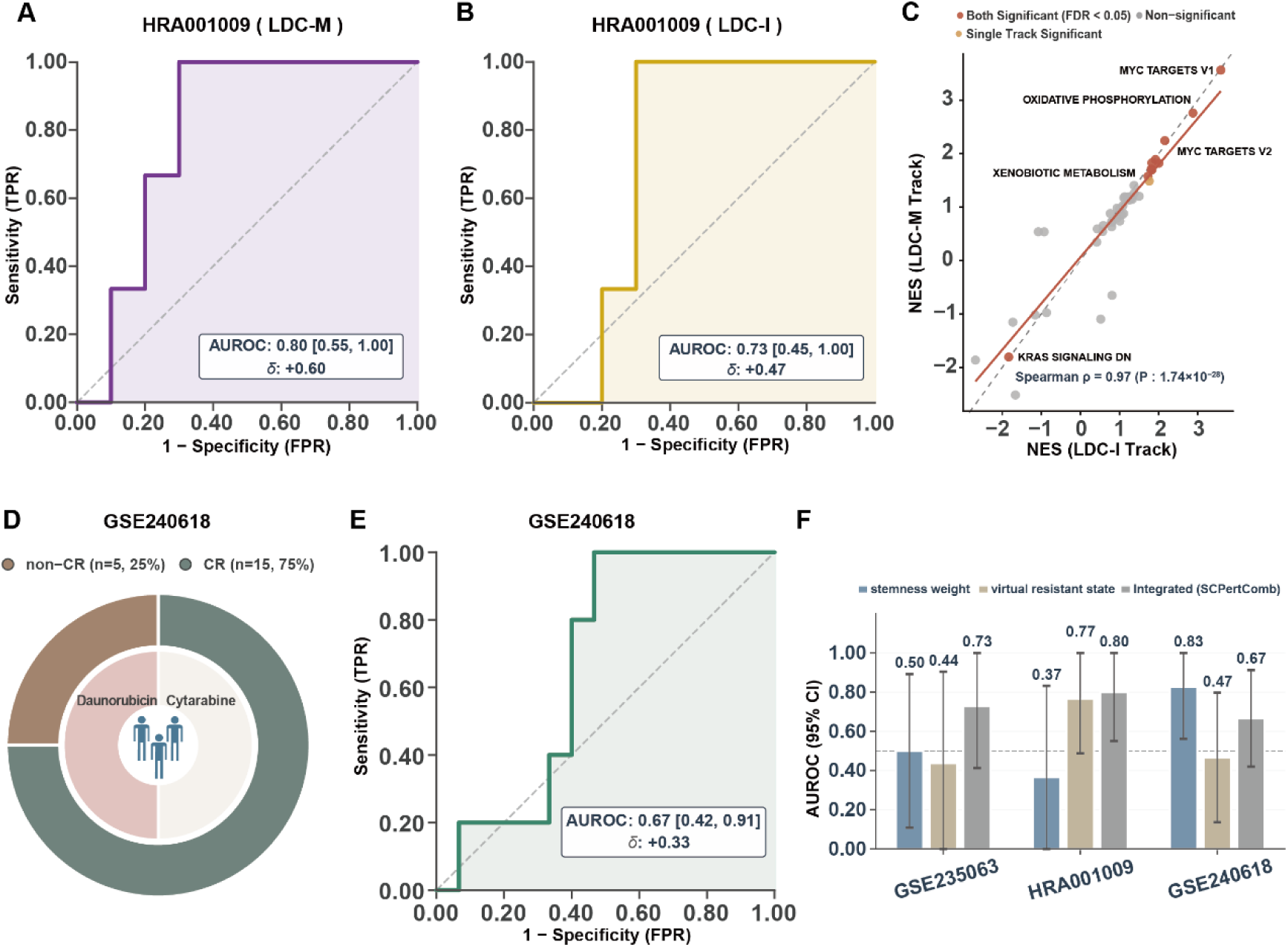
| Sensitivity analysis and independent clinical validation of ScPertComb. (A-. **B)** AUROC estimates for CRS in CR and non-CR patients from the AML main cohort under alternative LDC combination therapy assumptions. **(A)** all LDC patients assigned to LDC_I, and **(B)** all LDC patients assigned to LDC_M, with 95% bootstrap confidence intervals. **(C)** Concordance of Hallmark pathway enrichment scores between LDC_I and LDC_M treatment assumptions in the AML main cohort. Pathways with significant concordant positive or negative enrichment under both LDC-I and LDC-M assumptions are shown in red and blue, respectively; other pathways are shown in grey. The overall concordance was assessed using a two- sided Spearman rank correlation test. **(D) Clinical and treatment characteristics of the independent AML validation cohort** GSE240618**. (E) Discrimination between complete response and partial response patients in** GSE240618 **using the predefined ScPertComb configuration. (F)** Component ablation analysis of the composite resistance score (CRS) across three AML cohorts, comparing individual components against the integrated ScPertComb model. Error bars indicate 95% *CI*; the dashed line denotes AUROC = 0.50.

## References

1 Roohani, Y. H. et al. Virtual Cell Challenge: Toward a Turing test for the virtual cell. Cell 188, 3370–3374, doi:10.1016/j.cell.2025.06.008 (2025).

2 Sirenko, M. et al. Deconvoluting clonal and cellular architecture in IDH-mutant acute myeloid leukemia. Cell Stem Cell 32, 1102–1121.e1105, doi:10.1016/j.stem.2025.04.012 (2025).

3 van Gils, N., Denkers, F. & Smit, L. Escape From Treatment; the Different Faces of Leukemic Stem Cells and Therapy Resistance in Acute Myeloid Leukemia. Front Oncol 11, 659253, doi:10.3389/fonc.2021.659253 (2021).

4 Hablesreiter, R. et al. Resolving intra-tumor heterogeneity and clonal evolution of core-binding factor acute myeloid leukemia patients with single-cell resolution. Exp Hematol Oncol 14, 127, doi:10.1186/s40164-025-00718-4 (2025).

5 Yang, W. et al. Genomics of Drug Sensitivity in Cancer (GDSC): a resource for therapeutic biomarker discovery in cancer cells. Nucleic Acids Res 41, D955–961, doi:10.1093/nar/gks1111 (2013).

6 Barretina, J. et al. The Cancer Cell Line Encyclopedia enables predictive modelling of anticancer drug sensitivity. Nature 483, 603–607, doi:10.1038/nature11003 (2012).

7 Ghandi, M. et al. Next-generation characterization of the Cancer Cell Line Encyclopedia. Nature 569, 503–508, doi:10.1038/s41586-019-1186-3 (2019).

8. Seashore-Ludlow, B., et al. Harnessing Connectivity in a Large-Scale Small-Molecule Sensitivity Dataset. Cancer Discov 5, 1210-1223, doi:10.1158/2159-8290.Cd-15-0235 (2015).

9 Corsello, S. M. et al. Discovering the anti-cancer potential of non-oncology drugs by systematic viability profiling. Nat Cancer 1, 235–248, doi:10.1038/s43018-019-0018-6 (2020).

10 Callaway, E. Can AI build a virtual cell? Scientists race to model life’s smallest unit. Nature 643, 13–14, doi:10.1038/d41586-025-02011-0 (2025).

11 Wu, Z. et al. Single-Cell Techniques and Deep Learning in Predicting Drug Response. Trends Pharmacol Sci 41, 1050–1065, doi:10.1016/j.tips.2020.10.004 (2020).

12 Adduri, A. K. et al. Predicting cellular responses to perturbation across diverse contexts with State. Cell 189, 5914–5931.e5920, doi:10.1016/j.cell.2026.07.052 (2026).

13 Zheng, Z. et al. Enabling Single-Cell Drug Response Annotations from Bulk RNA-Seq Using SCAD. Adv Sci (Weinh) 10, e2204113, doi:10.1002/advs.202204113 (2023).

14 Hao, M. et al. Large-scale foundation model on single-cell transcriptomics. Nat Methods 21, 1481–1491, doi:10.1038/s41592-024-02305-7 (2024).

15 Wei, Z. et al. Benchmarking algorithms for generalizable single-cell perturbation response prediction. Nat Methods 23, 451–464, doi:10.1038/s41592-025-02980-0 (2026).

16 Chen, J. et al. Deep transfer learning of cancer drug responses by integrating bulk and single- cell RNA-seq data. Nature Communications 13, 6494, doi:10.1038/s41467-022-34277-7 (2022).

17 Kanemaru, K. et al. Author Correction: Spatially resolved multiomics of human cardiac niches. Nature 640, E4, doi:10.1038/s41586-025-08886-3 (2025).

18 Pellecchia, S., Viscido, G., Franchini, M. & Gambardella, G. Correction: Predicting drug response from single-cell expression profiles of tumours. BMC Med 22, 70, doi:10.1186/s12916-024-03289-z (2024).

19 Kuru, H. I., Cicek, A. E. & Tastan, O. From cell lines to cancer patients: personalized drug synergy prediction. Bioinformatics 40, doi:10.1093/bioinformatics/btae134 (2022).

20 Tian, P. et al. scPharm: Identifying Pharmacological Subpopulations of Single Cells for Precision Medicine in Cancers. Adv Sci (Weinh) 12, e2412419, doi:10.1002/advs.202412419 (2025).

21 Li, C. et al. scRank infers drug-responsive cell types from untreated scRNA-seq data using a target-perturbed gene regulatory network. Cell Rep Med 5, 101568, doi:10.1016/j.xcrm.2024.101568 (2024).

22 Bai, D., Ellington, C. N., Mo, S., Song, L. & Xing, E. P. AttentionPert: accurately modeling multiplexed genetic perturbations with multi-scale effects. Bioinformatics 40, i453–i461, doi:10.1093/bioinformatics/btae244 (2024).

23. Song, B. et al. Decoding Heterogenous Single-cell Perturbation Responses. bioRxiv, doi:10.1101/2023.10.30.564796 (2023).

24 Jia, Y. et al. Deep contrastive learning enables genome-wide virtual screening. Science 391, eads9530, doi:10.1126/science.ads9530 (2026).

25 Liu, X. et al. DrugFormer: Graph-Enhanced Language Model to Predict Drug Sensitivity. Adv Sci (Weinh) 11, e2405861, doi:10.1002/advs.202405861 (2024).

26 Chen, Y. & Zou, J. GenePert: Leveraging GenePT Embeddings for Gene Perturbation Prediction. bioRxiv, 2024.2010.2027.620513, doi:10.1101/2024.10.27.620513 (2024).

27 Yeh, C. H., Chen, Z. G., Liou, C. Y. & Chen, M. J. Homogeneous Space Construction and Projection for Single-Cell Expression Prediction Based on Deep Learning. Bioengineering (Basel) 10, doi:10.3390/bioengineering10090996 (2023).

28 Huang, K. & Liu, H. Identification of drug-resistant individual cells within tumors by semi- supervised transfer learning from bulk to single-cell transcriptome. Commun Biol 8, 530, doi:10.1038/s42003-025-07959-3 (2025).

29 Bunne, C. et al. Learning single-cell perturbation responses using neural optimal transport. Nat Methods 20, 1759–1768, doi:10.1038/s41592-023-01969-x (2023).

30 Schaefer, M. et al. Multimodal learning enables chat-based exploration of single-cell data. Nat Biotechnol, doi:10.1038/s41587-025-02857-9 (2025).

31 Sinha, S. et al. PERCEPTION predicts patient response and resistance to treatment using single- cell transcriptomics of their tumors. Nat Cancer 5, 938–952, doi:10.1038/s43018-024-00756-7 (2024).

32 Palma, A., Theis, F. J. & Lotfollahi, M. Predicting cell morphological responses to perturbations using generative modeling. Nature Communications 16, 505, doi:10.1038/s41467-024-55707-8 (2025).

33 Lotfollahi, M. et al. Predicting cellular responses to complex perturbations in high-throughput screens. Mol Syst Biol 19, e11517, doi:10.15252/msb.202211517 (2023).

34 Hetzel, L. et al. Predicting Cellular Responses to Novel Drug Perturbations at a Single-Cell Resolution. arXiv:2204.13545 (2022). https://arxiv.org/pdf/2204.13545.

35 Huang, W. & Liu, H. Predicting single-cell cellular responses to perturbations using cycle consistency learning. Bioinformatics 40, i462–i470, doi:10.1093/bioinformatics/btae248 (2024).

36 Roohani, Y., Huang, K. & Leskovec, J. Predicting transcriptional outcomes of novel multigene perturbations with GEARS. Nat Biotechnol 42, 927–935, doi:10.1038/s41587-023-01905-6 (2024).

37 Liu, L. et al. A pre-trained large generative model for translating single-cell transcriptomes to proteomes. Nat Biomed Eng 10, 1672–1691, doi:10.1038/s41551-025-01528-z (2026).

38 Cui, Y. & Yuan, Z. Prioritizing perturbation-responsive gene patterns using interpretable deep learning. Nature Communications 16, 6095, doi:10.1038/s41467-025-61476-9 (2025).

39 Zhao, L. et al. scDTL: enhancing single-cell RNA-seq imputation through deep transfer learning with bulk cell information. Brief Bioinform 25, doi:10.1093/bib/bbae555 (2024).

40 Zhu, O. & Li, J. Scouter predicts transcriptional responses to genetic perturbations with large language model embeddings. Nat Comput Sci 6, 21–28, doi:10.1038/s43588-025-00912-8 (2026).

41 Wei, X., Dong, J. & Wang, F. scPreGAN, a deep generative model for predicting the response of single-cell expression to perturbation. Bioinformatics 38, 3377–3384, doi:10.1093/bioinformatics/btac357 (2022).

42 Chen, Y. et al. A Machine Learning-Based Strategy Predicts Selective and Synergistic Drug Combinations for Relapsed Acute Myeloid Leukemia. Cancer Res 85, 2753–2768, doi:10.1158/0008-5472.CAN-24-3840 (2025).

43 Ianevski, A. et al. Single-cell transcriptomes identify patient-tailored therapies for selective co- inhibition of cancer clones. Nature Communications 15, 8579, doi:10.1038/s41467-024-52980-5 (2024).

44 Gonzalez, G. et al. Combinatorial prediction of therapeutic perturbations using causally inspired neural networks. Nat Biomed Eng 10, 1008–1025, doi:10.1038/s41551-025-01481-x (2026).

45 Wright, W. C. et al. An open-source screening platform accelerates discovery of drug combinations. Nat Commun 16, 11005, doi:10.1038/s41467-025-66223-8 (2025).

46 Jin, X. et al. In vivo Perturb-Seq reveals neuronal and glial abnormalities associated with autism risk genes. Science 370, doi:10.1126/science.aaz6063 (2020).

47 Yan, Y. et al. Multi-omic profiling highlights factors associated with resistance to immuno- chemotherapy in non-small-cell lung cancer. Nature Genetics 57, 126–139, doi:10.1038/s41588-024-01998-y (2024).

48 Baruch, E. N. et al. Cancer-induced nerve injury promotes resistance to anti-PD-1 therapy. Nature 646, 462–473, doi:10.1038/s41586-025-09370-8 (2025).

49 Ma, C. et al. AI-driven virtual cell models in preclinical research: technical pathways, validation mechanisms, and clinical translation potential. NPJ Digit Med 9, 25, doi:10.1038/s41746-025-02198-6 (2025).

50 Cui, H. et al. scGPT: toward building a foundation model for single-cell multi-omics using generative AI. Nat Methods 21, 1470–1480, doi:10.1038/s41592-024-02201-0 (2024).

51 Yang, F. et al. scBERT as a large-scale pretrained deep language model for cell type annotation of single-cell RNA-seq data. Nature Machine Intelligence 4, 852-+, doi:10.1038/s42256-022-00534-z (2022).

52 Shen, H. et al. Generative pretraining from large-scale transcriptomes for single-cell deciphering. iScience 26, 106536, doi:10.1016/j.isci.2023.106536 (2023).

53 Rosen, Y. et al. Universal cell embedding provides a foundation model for cell biology. Nature 656, 183–191, doi:10.1038/s41586-026-10689-z (2026).

54 Tsherniak, A. et al. Defining a Cancer Dependency Map. Cell 170, 564–576.e516, doi:10.1016/j.cell.2017.06.010 (2017).

55 Jingwen, H. in 2008 IEEE Conference on Cybernetics and Intelligent Systems. 1281–1284.

56 Chen, H. et al. Structural optimization design of BIW using NSGA-III and entropy weighted TOPSIS methods. Advances in Mechanical Engineering 15, doi:10.1177/16878132231220351 (2023).

57 Rink, P. & Brannath, W. Post-selection confidence bounds for prediction performance. Machine Learning 114, doi:10.1007/s10994-024-06632-w (2025).

58 George, E. & Foster, D. P. Calibration and empirical Bayes variable selection. Biometrika 87, 731–747, doi:10.1093/biomet/87.4.731 (2000).

59 Bodinier, B. et al. Predicting gene essentiality and drug response from preclinical perturbation screens with layered ensemble of autoencoders and predictors. Sci Rep 16, doi:10.1038/s41598-026-56381-0 (2026).

60 Dai J, Z. S., Tang J, Vähärautio A. (NCBI Gene Expression Omnibus, 2023).

61 Schaff D, W. P., Cote C, Lin K, Fasse A, Zhang N, Shaffer S. (NCBI Gene Expression Omnibus, 2024).

62 Zhang, Y. et al. Single-cell transcriptomics reveals multiple chemoresistant properties in leukemic stem and progenitor cells in pediatric AML. Genome Biol 24, 199, doi:10.1186/s13059-023-03031-7 (2023).

63 Huang, Y. C. et al. Copper-coordination driven nano-frameworks for efficient colorectal cancer chemo-immunotherapy by suppression of cancer cell stemness. Materials Today Bio 32, doi:10.1016/j.mtbio.2025.101707 (2025).

64 Hamdy, H. et al. Cancer stem cells and drug resistance in cancer: molecular mechanisms and therapeutic targets. Mol Biomed 7, doi:10.1186/s43556-026-00516-2 (2026).

65 Liu, X. et al. Increasing Cancer Stemness Drives Prostate Cancer Progression, Plasticity, Therapy Resistance and Poor Patient Survival. bioRxiv, 2025.2004.2027.650697, doi:10.1101/2025.04.27.650697 (2026).

66 Liberzon, A. et al. The Molecular Signatures Database Hallmark Gene Set Collection. Cell Systems 1, 417–425, doi:10.1016/j.cels.2015.12.004 (2015).

67 Zaykin, D. V. Optimally weighted Z-test is a powerful method for combining probabilities in meta-analysis. J Evol Biol 24, 1836–1841, doi:10.1111/j.1420-9101.2011.02297.x (2011).

68 Lipták, T. On the Combination of Independent Tests= Független mozgó szintes próbák összevont értékeléséről. A Magyar Tudományos Akadémia Matematikai Kutató Intézetének Közleményei 3, 171–197 (1958).

69 Fisher, R. A. Statistical Methods for Research Workers. (Oliver & Boyd, 1983).

70 Liu, T., Chu, T., Luo, X. & Zhao, H. Building a unified model for drug synergy analysis powered by large language models. Nature Communications 16, 4537, doi:10.1038/s41467-025-59822-y (2025).

71 Cao, J. et al. The single-cell transcriptional landscape of mammalian organogenesis. Nature 566, 496–502, doi:10.1038/s41586-019-0969-x (2019).

72 Ng, S. W. et al. A 17-gene stemness score for rapid determination of risk in acute leukaemia. Nature 540, 433–437, doi:10.1038/nature20598 (2016).

73 Graham, S. M., Vass, J. K., Holyoake, T. L. & Graham, G. J. Transcriptional analysis of quiescent and proliferating CD34+ human hemopoietic cells from normal and chronic myeloid leukemia sources. Stem Cells 25, 3111–3120, doi:10.1634/stemcells.2007-0250 (2007).

74 Subramanian, A. et al. Gene set enrichment analysis: A knowledge-based approach for interpreting genome-wide expression profiles. Proceedings of the National Academy of Sciences of the United States of America 102, 15545–15550, doi:10.1073/pnas.0506580102 (2005).

75 Tina, E., Prenkert, M., Höglund, M., Paul, C. & Tidefelt, U. Topoisomerase IIalpha expression in acute myeloid leukaemia cells that survive after exposure to daunorubicin or ara-C. Oncol Rep 22, 1527–1531, doi:10.3892/or_00000597 (2009).

76 Liu, G. et al. Elucidating the prognostic and therapeutic significance of TOP2A in various malignancies. Cancer Genet 288-289, 68-81, doi:10.1016/j.cancergen.2024.10.005 (2024).

77 Zimmerman, K. D., Espeland, M. A. & Langefeld, C. D. A practical solution to pseudoreplication bias in single-cell studies. Nature Communications 12, 738, doi:10.1038/s41467-021-21038-1 (2021).

78. Malfait, M. et al. Strategies for addressing pseudoreplication in multi-patient scRNA-seq data. bioRxiv, 2024.2006.2015.599144, doi:10.1101/2024.06.15.599144 (2024).

79 Ng, S. W. K. et al. A clinical laboratory-developed LSC17 stemness score assay for rapid risk assessment of patients with acute myeloid leukemia. Blood Adv 6, 1064–1073, doi:10.1182/bloodadvances.2021005741 (2022).

80 Vasseur, L. et al. LSC17 score complements genetics and measurable residual disease in acute myeloid leukemia: an ALFA study. Blood Adv 7, 4024–4034, doi:10.1182/bloodadvances.2023010155 (2023).

81 Kang, F., Yuan, H., Samarkhazan, H. S. & Tavakoli, F. Decoding the archipelago: single-cell biomarkers rechart the molecular geography of acute myeloid leukemia. Cell Commun Signal 24, doi:10.1186/s12964-026-02734-1 (2026).

82 Williams, M. S., Basma, N. J., Amaral, F. M. R., Wiseman, D. H. & Somervaille, T. C. P. Blast cells surviving acute myeloid leukemia induction therapy are in cycle with a signature of FOXM1 activity. BMC Cancer 21, 1153, doi:10.1186/s12885-021-08839-9 (2021).

83 Baran, N. et al. Minimal Residual Disease in Acute Myeloid Leukemia Following Induction Chemotherapy Can be Effectively Eradicated By Targeting Mitochondrial Metabolism. Blood 142, doi:10.1182/blood-2023-186514 (2023).

84 Trastulla, L., Noorbakhsh, J., Vazquez, F., McFarland, J. & Iorio, F. Computational estimation of quality and clinical relevance of cancer cell lines. Mol Syst Biol 18, e11017, doi:10.15252/msb.202211017 (2022).

85 Wawrzak-Pienkowska, K. et al. Differences in treatment outcome between translational platforms in developing therapies for gastrointestinal cancers. Eur J Pharmacol 991, 177309, doi:10.1016/j.ejphar.2025.177309 (2025).

86 Willoch-Allen, K. et al. A multi-center study on the consistency of drug sensitivity testing in patients with acute myeloid leukemia. NPJ Precis Oncol 10, doi:10.1038/s41698-026-01480-4 (2026).

87 Batlle, E. & Clevers, H. Cancer stem cells revisited. Nat Med 23, 1124–1134, doi:10.1038/nm.4409 (2017).

88 Clauzon, L. et al. Hallmarks of epithelial-mesenchymal plasticity in cancer. Mol Cancer 25, doi:10.1186/s12943-026-02690-x (2026).

89 Suvac, A., Ashton, J. & Bristow, R. G. Tumour hypoxia in driving genomic instability and tumour evolution. Nat Rev Cancer 25, 167–188, doi:10.1038/s41568-024-00781-9 (2025).

90 Chen, C. et al. Engineering tumor spatial heterogeneity in vitro. Adv Drug Deliv Rev 229, 115757, doi:10.1016/j.addr.2025.115757 (2026).

91 Kelly, L. M., Fenouille, N., Wood, K. C. & Puissant, A. Exploiting tumor lineage features for precision cancer therapy. Trends Cancer 12, 328–347, doi:10.1016/j.trecan.2025.12.004 (2026).

92 Zhang, G. et al. Deciphering the platinum resistance heterogeneity landscape of Ovarian cancer through integrated single-cell and spatial transcriptomics data. *npj Precision Oncology*, doi:10.1038/s41698-026-01651-3 (2026).

93 Navarro, P. et al. Multicenter study correlating molecular characteristics and clinical outcomes of cancer cases with patient-derived organoids. J Exp Clin Cancer Res 44, 182, doi:10.1186/s13046-025-03437-0 (2025).

94 Wen, Q. et al. Spatial transcriptomics in cancer research: insights into tumorigenesis, diagnosis and therapeutics. Cell Death Discov, doi:10.1038/s41420-026-03092-0 (2026).

95 Fisher, R. A. On the "Probable Error" of a Coefficient of Correlation Deduced from a Small Sample. Metron 1, 3–32 (1921).

96 Szklarczyk, D. et al. The STRING database in 2021: customizable protein-protein networks, and functional characterization of user-uploaded gene/measurement sets. Nucleic Acids Res 49, D605–d612, doi:10.1093/nar/gkaa1074 (2021).

97 Ghiassian, S. D., Menche, J. & Barabási, A. L. A DIseAse MOdule Detection (DIAMOnD) algorithm derived from a systematic analysis of connectivity patterns of disease proteins in the human interactome. PLoS Comput Biol 11, e1004120, doi:10.1371/journal.pcbi.1004120 (2015).

98 Tibshirani, R. Regression Shrinkage and Selection Via the Lasso. Journal of the Royal Statistical Society: Series B (Methodological) 58, 267–288, doi:10.1111/j.2517-6161.1996.tb02080.x (1996).

99 Safavian, S. R. & Landgrebe, D. A survey of decision tree classifier methodology. *IEEE Transactions on Systems*, Man, and Cybernetics 21, 660–674, doi:10.1109/21.97458 (1991).

100 Guyon, I., Weston, J., Barnhill, S. & Vapnik, V. Gene Selection for Cancer Classification using Support Vector Machines. Machine Learning 46, 389–422, doi:10.1023/a:1012487302797 (2002).

101 Zou, H. & Hastie, T. Regularization and variable selection via the elastic net. Journal of the Royal Statistical Society: Series B (Statistical Methodology) 67, 301–320, 10.1111/j.1467-9868.2005.00503.x (2005).

102 Seeger, M. Gaussian processes for machine learning. Int J Neural Syst 14, 69–106, doi:10.1142/s0129065704001899 (2004).

103 Huber, P. J. in Wiley Series in Probability and Statistics (Wiley, New York, 1981).

104 Breiman, L. Random Forests. *Machine Learning* 45, 5–32, doi:10.1023/A:1010933404324 (2001).

105 Friedman, J. H. Greedy function approximation: A gradient boosting machine. Annals of Statistics 29, 1189–1232, doi:10.1214/aos/1013203451 (2001).

106 Smola, A. J. & Schölkopf, B. A tutorial on support vector regression. Statistics and Computing 14, 199–222, doi:10.1023/b:Stco.0000035301.49549.88 (2004).

107 Hornik, K. Approximation capabilities of multilayer feedforward networks. Neural Networks 4, 251–257, 10.1016/0893-6080(91)90009-T (1991).

108 Mood, A. M., Graybill, F. A. & Boes, D. C. Introduction to the Theory of Statistics. 3 edn, (McGraw-Hill, 1974).

109 Nagelkerke, N. J. A note on a general definition of the coefficient of determination. Biometrika (1991).

110 Pearson, K. & Galton, F. VII. Note on regression and inheritance in the case of two parents. Proceedings of the Royal Society of London Series A 58, 240–242, doi:10.1098/rspl.1895.0041 (1895).

111 Spearman, C. The Proof and Measurement of Association between Two Things. The American Journal of Psychology 15, 72–101, doi:10.2307/1412159 (1904).

112 Brodersen, K. H., Ong, C. S., Stephan, K. E. & Buhmann, J. M. in 2010 20th international conference on pattern recognition. 3121-3124 (IEEE).

113 Lambo, S. et al. A longitudinal single-cell atlas of treatment response in pediatric AML. Cancer Cell 41, 2117–2135.e2112, doi:10.1016/j.ccell.2023.10.008 (2023).

114 Oetjen, K. A. et al. Human bone marrow assessment by single-cell RNA sequencing, mass cytometry, and flow cytometry. JCI Insight 3, doi:10.1172/jci.insight.124928 (2018).

115 Andreatta, M. & Carmona, S. J. UCell: Robust and scalable single-cell gene signature scoring. Comput Struct Biotechnol J 19, 3796–3798, doi:10.1016/j.csbj.2021.06.043 (2021).

116. Python Language Reference, version 3.8.5 (2020).

117 R: A Language and Environment for Statistical Computing (R Foundation for Statistical Computing, Vienna, Austria, 2023).

118 Benjamini, Y. & Hochberg, Y. CONTROLLING THE FALSE DISCOVERY RATE - A PRACTICAL AND POWERFUL APPROACH TO MULTIPLE TESTING. Journal of the Royal Statistical Society Series B- Statistical Methodology 57, 289–300, doi:10.1111/j.2517-6161.1995.tb02031.x (1995).

